# An Uncharacterized 600-Million-Year-Old +2 Dual-Coding Gene Family Embedded Inside the Human Leaky-Scanning Regulators *PRRC2A* and *PRRC2B*

**DOI:** 10.64898/2026.12.09.772624

**Authors:** Pratik Koppikar

## Abstract

The phenomenon of overprinting, where multiple proteins are encoded from the same genomic context, driven by overlapping reading frames, is incredibly rare in humans. We identify a conserved overprinted family of proteins in humans within the +2 frame of the translation regulators *PRRC2A* and *PRRC2B*, dubbed *alt-PRRC2A* and *alt-PRRC2B*. Although unnamed database stubs exist, they still lack gene symbols, annotations in RefSeq or GTEx, or any published characterization. We establish that these +2 frame encoded proteins arose in early deuterostomes *∼* 580 Mya and continued to persist in the canonical *PRRC2A* and *PRRC2B* genes while being pseudogenized in *PRRC2C. PRRC2C* therefore is a natural evolutionary control, and we utilize comparative tests for synonymous constraint, preservation of residues, and removal of stop codons in *PRRC2A* and *PRRC2B* regions against it. We find in both *PRRC2A* and *PRRC2B*, but not in *PRRC2C*, a depletion in humans of stop codons in the +2 frame caused by silent mutations in the canonical frame, establishing purifying selection of the region. We further provide evidence for the translation of the alternative peptides by verifying in the mass spectrometry PeptideAtlas database the presence of *alt-PRRC2A*. We rule out alternative splicing with GTEx splice junctions and note that GENCODE Ribo-seq reveals a conserved +2 upstream overlapping open reading frame crossing a suboptimal Frame-0 start codon. We therefore hypothesize that due to the leaky-scanning regulatory nature of the *PRRC2* family, this open reading frame helps to form an *ATF4*-like reinitiation circuit inside the regulatory genes themselves.

**Graphical Abstract:** Human *PRRC2A* and *PRRC2B* share an ancestral +2 upstream overlapping ORF (uoORF) and exact 183 nt reinitiation spacer bypassing the suboptimal +4 T Frame-0 start (G/ATG/T) to translate a 130/142-aa dual-coding protein (*alt-PRRC2A/B*) born in early deuterostomes (*∼* 580 Mya), lost in *PRRC2C*, and actively purged of Frame-0-silent / Frame-+2-nonsense mutations across 807,162 human exomes and genomes (0/35 QC-PASS non-CpG sites observed vs. 17.6% in non-stop sites and *PRRC2C*).

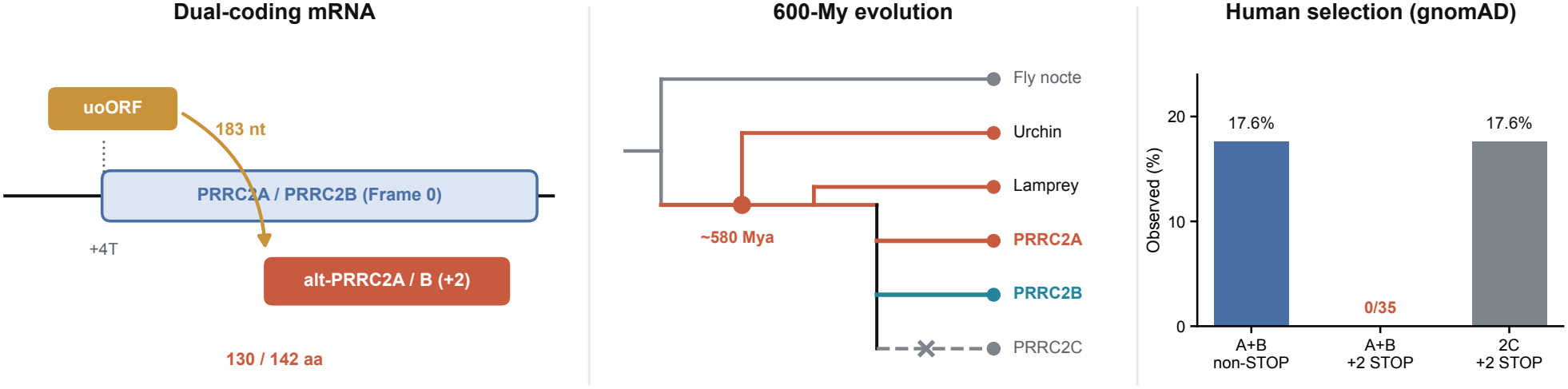

## 1. Introduction

In viruses and compact prokaryotic genomes, overlapping reading frames are a well-established strategy for packing additional regulatory proteins into limited sequence space^1,2^. In the human genome, by contrast, bona fide dual-coding exons, where two unrelated amino-acid sequences are translated from overlapping reading frames of the same genomic exon, are rare. Fewer than two dozen human dual-coding loci have been experimentally validated or shown to evolve under dual-frame purifying selection. Known examples span alternative-promoter and splicing loci such as *CDKN2A*, which translates p16INK4a and p14ARF (murine p19ARF) from distinct first exons spliced into a shared dual-coding exon 2^3,4^, as well as single-mRNA bicistronic loci including *GNAS*^5^, *ATXN1*^6^, *POLG*^7^, *FUS*^8^, and *RPL36*^9^. Because genome annotation pipelines and clinical variant-effect predictors routinely assume one reading frame per coding exon, uncharacterized dual-coding proteins remain invisible to standard comparative genomics, transcriptomics, and clinical variant interpretation^10,11^.

The human *PRRC2* family comprises *PRRC2A* on chromosome 6 (historically *BAT2* in the MHC class III region), *PRRC2B* on chromosome 9, and *PRRC2C* on chromosome 1. Together they encode three large, predominantly intrinsically disordered RNA-binding proteins of 2,150–2,900 aa that localize to stress granules and are strongly intolerant to loss-of-function variation^12–16^. Over the past several years, independent biochemical and ribosome-profiling studies have converged on a central cellular role for the *PRRC2* family: all three paralogs associate with the eIF3 translation initiation complex and cooperate with eIF4G2 to promote ribosomal leaky scanning past inhibitory upstream open reading frames (uORFs) and overlapping uORFs (uoORFs), thereby governing the translation of proliferation, cell-cycle, and neurodevelopmental mRNAs^12–14^. In addition, *PRRC2A* acts as an *m*^6^A-binding regulator of oligodendroglial specification and myelination^17^, while the invertebrate ortholog *nocte* controls sensory temperature entrainment of the circadian clock in *Drosophila*^18^.

Despite growing interest in the *PRRC2* family, its N-terminal “BAT2” domain, spanning roughly the first 200 amino acids of all three paralogs (InterPro IPR009738), has remained structurally and functionally uncharacterized. A February 2026 comparative study of the human *PRRC2* paralogs explicitly noted that BAT2 lacks a stable structure and has no known function, while reporting unexplained compositional divergence between the BAT2 region of *PRRC2C* and those of *PRRC2A* and *PRRC2B*^14^.

Here, we show that coding exons 2–6 of the BAT2 region of *PRRC2A* and *PRRC2B* are dual-coding, housing a 600-million-year-old +2 reading frame encoding *alt-PRRC2A* and *alt-PRRC2B* that originated in early deuterostomes and was lost specifically in *PRRC2C* before the origin of jawed vertebrates. By combining 100-vertebrate comparative genomics, within-gene synonymous null modeling, mutation-class-stratified purifying selection across 807,162 human exomes and genomes in gnomAD v4.1^15,16^, GTEx v8 splice-junction profiling via recount3/Snaptron^19,20^, and GENCODE Phase I ribosome-profiling annotations^21^, we establish that *alt-PRRC2A* and *alt-PRRC2B* are under active protein-level purifying selection in living humans. We also uncover a candidate uoORF reinitiation architecture shared across the *PRRC2* transcripts, re-annotate 23 ClinVar variants^22^, and design genomically audited base- and prime-editing knockout switches for experimental dissection.

## 2. Results

### 2.1 A genome-wide 100-vertebrate screen uncovers a conserved +2 dual-coding family inside *PRRC2A* and PRRC2B

To search systematically for uncharacterized dual-coding exons without relying on existing gene annotations, we scanned all 23,183 canonical human protein-coding transcripts from UCSC knownCanonical across 100 vertebrate alignments for long, stop-free +1 or +2 reading frames with localized spikes in fourfold degenerate (4D) synonymous-site conservation relative to flanking coding sequence. After filtering out single-exon artifacts, readthrough transcripts, and previously annotated overlapping loci, two paralogous loci stood out at the top of the multi-exon rankings: a 142-codon +2 open reading frame across coding exons 2–6 of *PRRC2B* (raw rank 2 genome-wide) and its 130-codon homolog across coding exons 2–6 of *PRRC2A* (raw rank 29; Fig. 1a, Supplementary Tables S1 and S6a).

**Figure 1.**
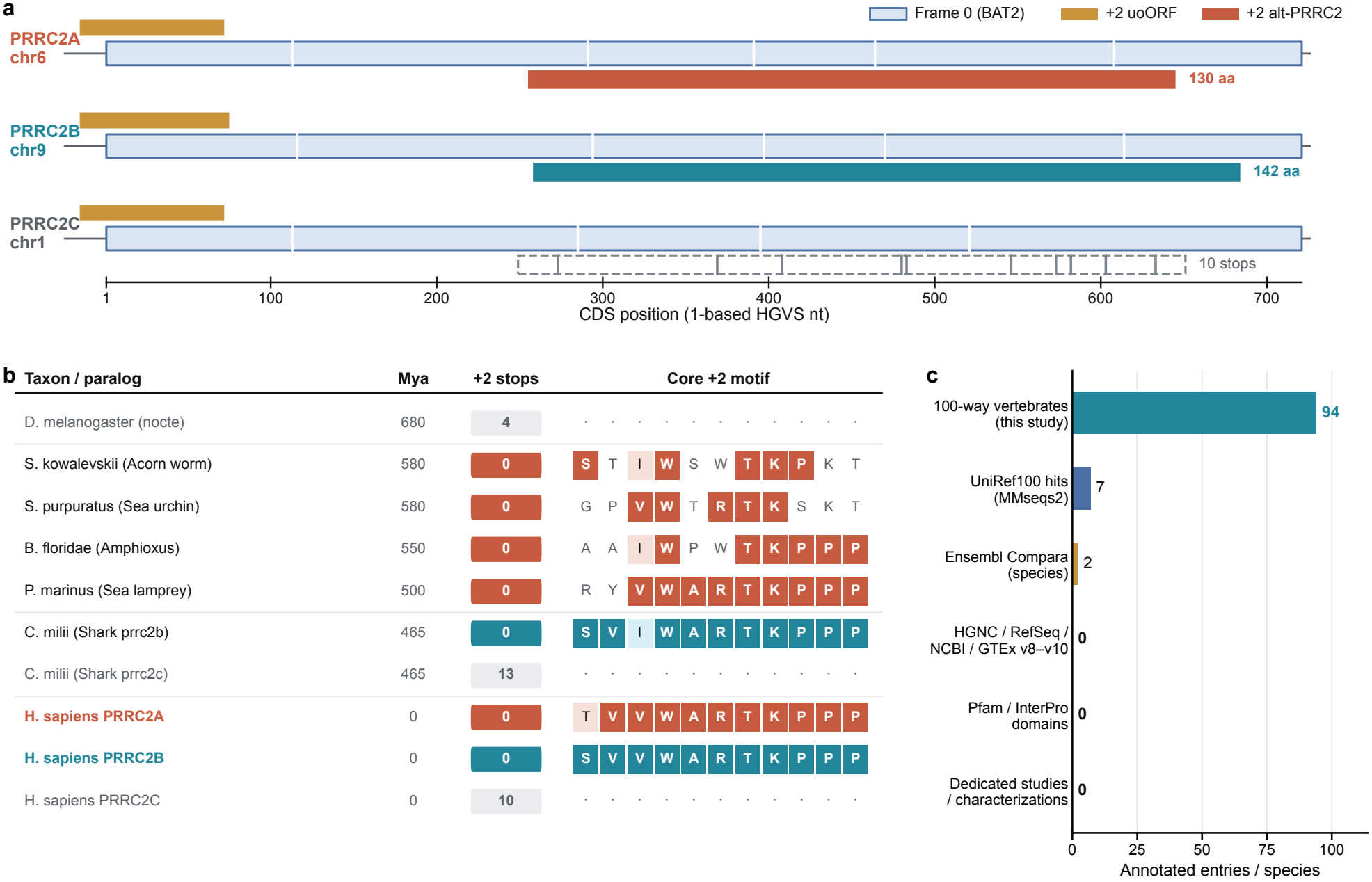
Genomic architecture, 600-million-year deuterostome origin, and database blind spot of *alt-PRRC2A* and *alt-PRRC2B*. **a**, To-scale schematic of CDS nucleotides c.1--c.720 spanning coding exons 1–6 of human *PRRC2A* (chr6) and *PRRC2B* (chr9) and homologous coding exons 1–5 of the pseudogenized paralog *PRRC2C* (chr1). Frame-0 BAT2 coding exons are shown in light slate blue (white vertical ticks denote exact hg38 exon junctions), the conserved +2 upstream overlapping ORF (uoORF, starting at c.-16) in ochre, and the embedded +2 reading frame (*alt-PRRC2A*, 130 aa, terracotta; *alt-PRRC2B*, 142 aa, petrol teal; pseudogenized *PRRC2C* bearing all 10 exact internal stop ticks, dashed gray). **b**, Evolutionary emergence and conservation across ten representative animal lineages spanning 680 million years, showing divergence time (Mya), internal +2 stop-codon counts across the homologous core, and the aligned 11-residue C-terminal SVVWARTKPPP signature motif (solid colored tiles indicate exact matches to the consensus; light tiles indicate biochemically conservative substitutions). **c**, Database annotation gap comparing the 94 vertebrate orthologs recovered for *alt-PRRC2B* in our 100-way alignment against current counts in UniRef100 (7 MMseqs2 hits), Ensembl Compara (2 species: human and mouse), HGNC/RefSeq/NCBI Gene/GTEx v8–v10 (0), Pfam/InterPro (0), and dedicated studies or characterizations (0).

Both embedded polypeptides, *alt-PRRC2A* and *alt-PRRC2B*, occupy the C-terminal half and immediate flank of the unstructured N-terminal BAT2 domain, spanning Frame-0 codons 85–215 (c.255--c.644) in *PRRC2A* and codons 86– 228 (c.258--c.683) in *PRRC2B*. They share 59% amino-acid identity across their aligned 129-residue core and 53% overall across three conserved sequence blocks: an N-terminal alanine-rich tract, a central basic/aliphatic core, and a C-terminal proline-capped VVWARTKPPP motif (sequences in Supplementary Table S6a). By contrast, the homologous coding exon 2–5 span of the third human paralog, *PRRC2C* (c.249--c.650), carries 10 in-frame stop codons in Frame +2 (Fig. 1a), providing a built-in evolutionary negative control.

Auditing public sequence and literature databases showed that both loci remain largely unannotated (Fig. 1c). HAVANA/GENCODE includes two unnamed “novel protein” stub records corresponding to these +2 ORFs inside *PRRC2A* and *PRRC2B*, whose UniProtKB/TrEMBL entries were first published on May 25, 2022^23,24^ (full Ensembl and UniProt identifiers in Supplementary Table S6a). UniProt assigns the *alt-PRRC2A* record a Protein Existence score of PE=1 based on mass-spectrometry peptide detection in PeptideAtlas/ProteomeXchange^25,26^, confirming physical translation in human samples, whereas *alt-PRRC2B* remains PE=4. Yet neither locus has ever been named or studied: both have zero HGNC gene symbols, zero NCBI Gene or RefSeq accessions, zero GTEx v8/v10 expression entries, zero Pfam or InterPro domain classifications, and zero published characterizations or dedicated studies across PubMed, Europe PMC, or bioRxiv. Ensembl Compara records orthologs only in human and mouse, and searching *alt-PRRC2B* against UniRef100 with MMseqs2 returned only 7 hits, compared with 94 stop-free vertebrate orthologs in our 100-way genomic alignment.

### 2.2 The +2 reading frame originated at the base of deuterostomes *∼* 580 million years ago and pseudogenized in *PRRC2C* before jawed vertebrates

To determine when the +2 reading frame arose and why *PRRC2C* lacks it, we retrieved full-length *PRRC2*/*nocte* coding sequences spanning protostomes, basal deuterostomes, jawless vertebrates, cartilaginous fish, and mammals, and translated their homologous BAT2 regions in all three forward reading frames (Fig. 1b; Supplementary Tables S2a and S6b).

In the protostome outgroup *Drosophila nocte*, which diverged roughly 680 million years ago (Mya), the N-terminal BAT2 domain is well conserved in Frame 0, but both Frame +1 and Frame +2 are disrupted by 4 internal stop codons with no homology to *alt-PRRC2*. By the crown deuterostome divergence separating Ambulacraria from Chordata around 580 Mya, however, the +2 reading frame is intact: both acorn worm and sea urchin carry 0 internal stop codons in Frame +2, versus 3 and 5 stops in Frame +1, and already encode the N-terminal initiator and proto-C-terminal W[S/T][W/R]TK motif (Fig. 1b). In amphioxus around 550 Mya, the +2 frame remains stop-free and establishes both the alanine-rich tract and the proline-capped C-terminus. By sea lamprey around 500 Mya, the +2 protein has assembled nearly its complete modern architecture.

Following the two rounds of early vertebrate whole-genome duplication that split ancestral *PRRC2* into *PRRC2A, PRRC2B*, and *PRRC2C*, the fate of the +2 frame diverged before jawed vertebrates emerged. In elephant shark around 465 Mya, *prrc2b* retains an intact, stop-free +2 ORF with 0 stops in Frame +2 versus 5 in Frame +1 and every major human motif conserved, whereas *prrc2c* is already pseudogenized in Frame +2 with 13 internal stop codons. We also audited rare ray-finned fish UniProt entries from sterlet and marine medaka that appear to fuse BAT2 in-frame with *alt-PRRC2*; exon-coordinate inspection showed that these are automated gene-model frameshift or exon-skipping artifacts rather than ancestral single-chain fusions (Supplementary Table S6b). Together, these data place the origin of *alt-PRRC2* on the deuterostome stem prior to the *∼* 580 Mya crown deuterostome divergence and its paralog-specific loss in *PRRC2C* before 465 Mya.

### 2.3 Vertebrate synonymous-site conservation, frame-specific stop purging, and +2 amino-acid preservation demonstrate protein-level purifying selection

An extended alternative reading frame could in principle survive passively if local nucleotide composition disfavors stop codons or if Frame-0 exons harbor conserved RNA elements. To separate true protein-level purifying selection in Frame +2 from compositional or cis-regulatory confounders, we performed three orthogonal comparative tests across a non-redundant 32-vertebrate reference panel spanning primates to teleost fish (Panel-32), benchmarking *PRRC2A* and *PRRC2B* directly against their pseudogenized paralog *PRRC2C* (Fig. 2; complete comparative statistics in Supplementary Table S2b).

**Figure 2.**
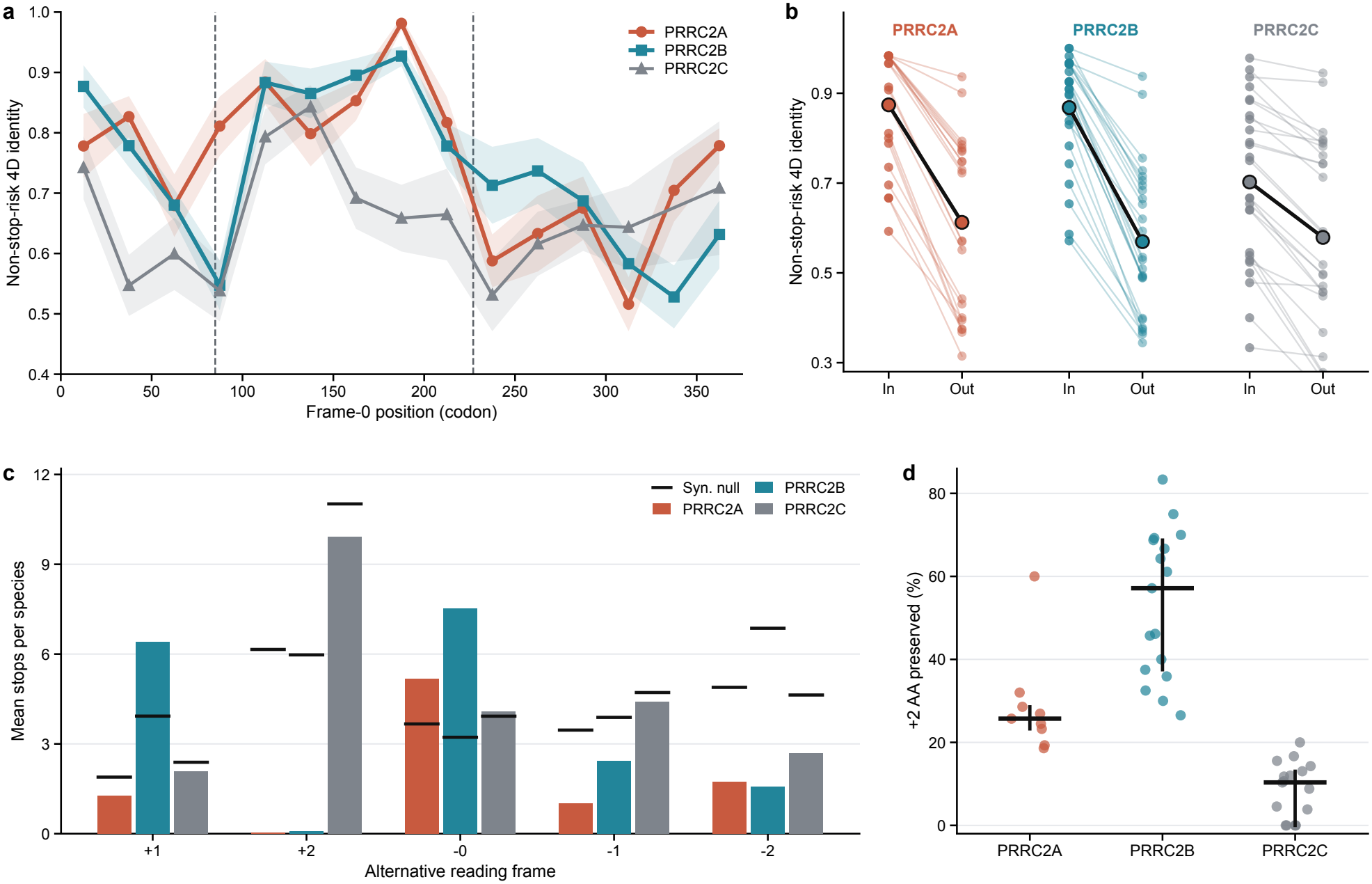
Orthogonal vertebrate signatures of purifying selection acting specifically on Frame +2 of *PRRC2A* and *PRRC2B*. **a**, Sliding-window (25-codon bins, codons 0–375) strict non-stop-risk fourfold degenerate (4D) synonymous identity (mean *±*1 species s.e. across Panel-32 vertebrates) for *PRRC2A* (terracotta, *n* = 22 species), *PRRC2B* (petrol teal, *n* = 26), and the pseudogenized paralog control *PRRC2C* (gray, *n* = 26). Vertical dashed lines mark the +2 dual-coding span (codons 85–227). **b**, Paired per-species strict non-stop-risk 4D identity inside versus outside the +2 span (one paired slope per vertebrate species; bold lines and circles denote species means; *PRRC2A* 22/22 and *PRRC2B* 26/26 species inside *>* outside, exact paired Wilcoxon *P* = 2.38 × 10^−7^ and *P* = 1.49 × 10^−8^; inside-minus-outside Δ significantly exceeds *PRRC2C*, Mann–Whitney *P* = 3.74 × 10^−6^ and *P* = 1.06 × 10^−7^). **c**, Mean stop-codon counts per species across all five alternative reading frames (+1, +2, *−*0, *−*1, *−*2) within the homologous dual-coding span for *PRRC2A* (*n* = 22), *PRRC2B* (*n* = 25), and *PRRC2C* (*n* = 22), compared against each species’ own 300-replicate flanking-codon synonymous null expectation (horizontal black bars). Only Frame +2 collapses to near-zero stops (0.05 and 0.08 stops versus 6.15 and 5.97 expected in *PRRC2A* and *PRRC2B*, exact paired Wilcoxon *P* = 2.38 × 10^−7^ and *P* = 2.98 × 10^−8^), whereas *PRRC2C* averages 9.91 stops. **d**, Fraction of Frame-0-divergent alignment columns at which the overlapping +2 amino acid(s) directly touched by the mutated nucleotide(s) remain identical to human across Panel-32 vertebrates (horizontal black bars = medians, vertical bars = IQR; *PRRC2A* mean 28.8%, *PRRC2B* 53.5% versus *PRRC2C* 8.3%; Mann–Whitney *P* = 3.14 × 10^−5^ and *P* = 3.39 × 10^−7^).

First, we measured synonymous-site conservation strictly at non-stop-risk fourfold degenerate (4D) codons in Frame 0: sites where the third nucleotide is synonymous in Frame 0, acts as the predominantly missense first position in Frame +2, and cannot generate a Frame +2 stop codon because the next Frame-0 codon does not begin with AA, AG, or GA. Across 25-codon sliding windows, strict non-stop-risk 4D identity climbs steeply across the +2 ORF in both *PRRC2A* and *PRRC2B*, peaking at 0.93–0.98 over the conserved VVWARTKPPP core before dropping sharply past the +2 stop codon (Fig. 2a). Collapsing to one inside and one outside measurement per species to avoid pairwise pseudoreplication, all 22 *PRRC2A* species showed a mean inside identity of 0.874 versus 0.613 outside (Δ = +0.262, exact paired Wilcoxon *P* = 2.38 × 10^−7^). Likewise, all 26 *PRRC2B* species showed 0.868 inside versus 0.570 outside (Δ = +0.298, *P* = 1.49 × 10^−8^; Fig. 2b). Identical elevation replicated across all 8 independent vertebrate clades (*P* = 3.91 × 10^−3^ for both genes) and across all 4D codons (Supplementary Tables S2b and S6b). Although the pseudogenized paralog *PRRC2C* shows a modest regional baseline elevation across the same N-terminal exons (Δ = +0.123), direct between-paralog tests confirm that both *PRRC2A* and *PRRC2B* carry more than double the synonymous constraint of *PRRC2C* (Mann–Whitney *P* = 3.74 × 10^−6^ and 1.06 × 10^−7^).

Second, we quantified stop-codon depletion across all five alternative reading frames within the homologous dual-coding span and benchmarked each species against a within-gene flanking-codon synonymous null (Fig. 2c). In human hg38, Frame +2 contains 0 stops versus 7.59 expected in *PRRC2A* and 0 versus 5.76 expected in *PRRC2B*, compared with 10 observed versus 12.61 expected in *PRRC2C*. Across Panel-32 vertebrates, only Frame +2 collapses to near-zero stops: a mean of 0.05 stops versus 6.15 expected in *PRRC2A* (21/22 stop-free, exact paired Wilcoxon *P* = 2.38 × 10^−7^) and 0.08 versus 5.97 expected in *PRRC2B* (23/25 stop-free, *P* = 2.98 × 10^−8^). Within the same DNA sequences, Frame +2 carries far fewer stops than every other alternative frame, which retain 1.00–7.52 stops on average (within-gene Wilcoxon max *P ≤* 1.51 × 10^−5^). Although antisense frames *−*1 and *−*2 also lie below the flanking-codon null due to local GC3 shifts and antisense stop-shadowing, a within-window codon-bag shuffle on hg38 holding exact local GC3 and codon composition constant confirms strong depletion in Frame +2, with empirical *P* = 2.00 × 10^−3^ for *PRRC2A* and 4.00 × 10^−3^ for *PRRC2B* versus *P* = 0.135 for *PRRC2C* (Supplementary Tables S2b and S6b). Across the full 100-way alignment, 74/84 covered *PRRC2A* vertebrates and 94/98 *PRRC2B* vertebrates are completely stop-free in Frame +2, including 100% of covered mammals, whereas 0/85 *PRRC2C* vertebrates are stop-free (mean 9.69 stops).

Third, we tested whether Frame +2 preserves its own amino-acid sequence when the host BAT2 protein mutates. At alignment columns inside the overlap where the Frame-0 amino acid diverged from human, the overlapping +2 residues directly touched by mutated nucleotides remained identical to human at 28.8% of sites in *PRRC2A* and 53.5% in *PRRC2B*, compared with 8.3% in *PRRC2C* (Fig. 2d; Mann–Whitney *P* = 3.14 × 10^−5^ and 3.39 × 10^−7^). Evaluating the upstream +2 codon yields the same conclusion (Supplementary Table S6b).

### 2.4 Population variation across 807,162 human exomes and genomes demonstrates active purifying selection on *alt-PRRC2A* and *alt-PRRC2B* in living humans

Deep vertebrate conservation alone cannot rule out the possibility that a dual-coding gene recently became dispensable in humans. To test directly whether *alt-PRRC2A* and *alt-PRRC2B* remain under purifying selection in living human populations, we analyzed all quality-control-passing (QC-PASS) single-nucleotide variants across coding exons 2–6 of *PRRC2A* and *PRRC2B* and homologous coding exons 2–5 of *PRRC2C* in gnomAD v4.1, spanning 807,162 exomes and genomes^15,16^. Both host genes are strongly haploinsufficient in gnomAD v4.1, with pLI = 1.00 and LOEUF *≤* 0.343 (Supplementary Table S6a). To decouple selection on Frame +2 from Frame 0 and control for mutational-rate differences, we enumerated every possible single-nucleotide substitution inside the +2 coding span, stratified all sites into CpG transitions, non-CpG transitions, and transversions, and compared Frame +2 consequences while holding the Frame-0 consequence constant (Fig. 3; full counts and exact CMH audit in Supplementary Table S3a,b).

**Figure 3.**
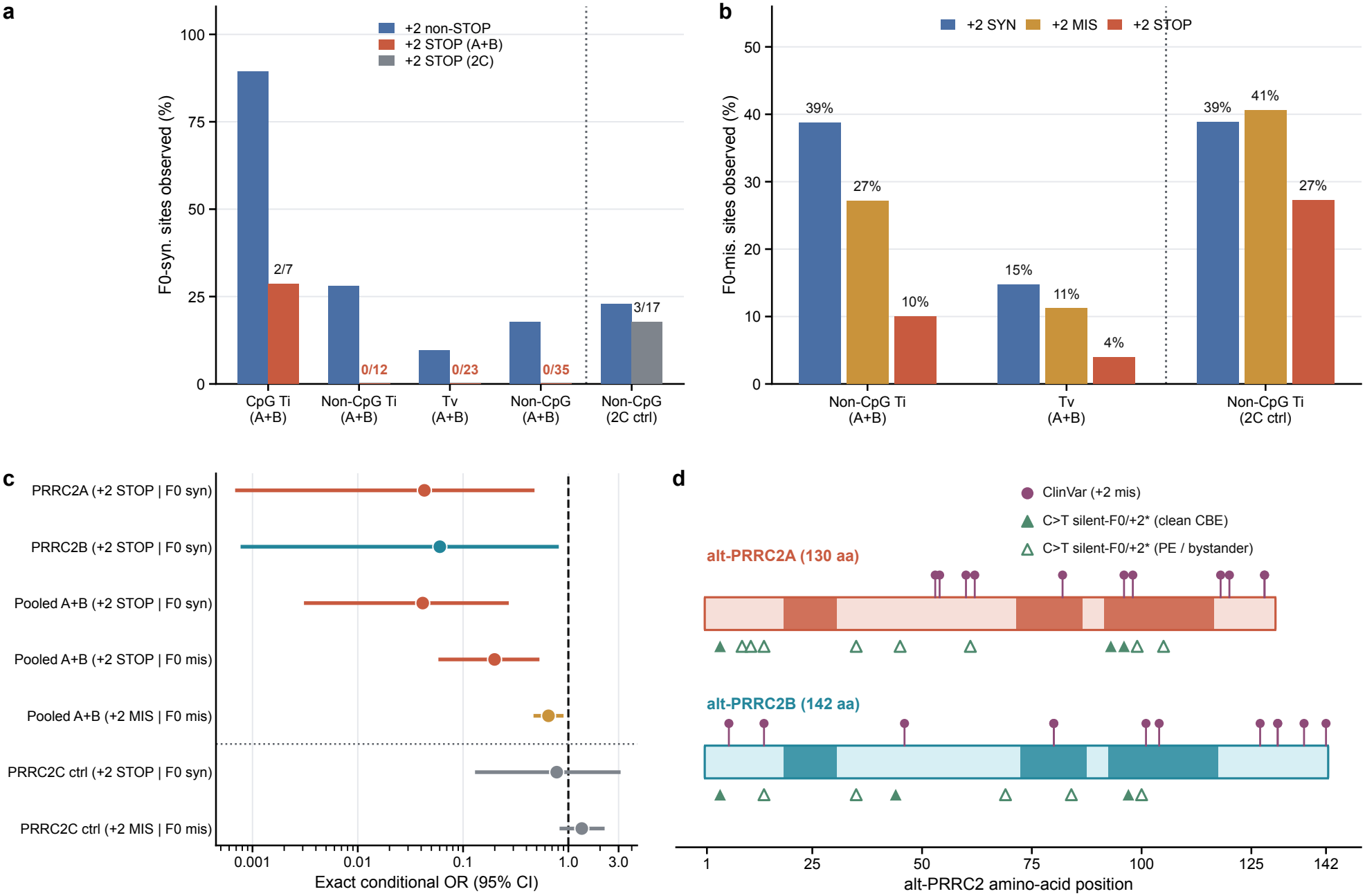
Active purifying selection on *alt-PRRC2A* and *alt-PRRC2B* across 807,162 human exomes and genomes in gnomAD v4.1 (QC-PASS) and clinical variant mapping. **a**, Fraction of possible Frame-0-synonymous SNVs observed in gnomAD v4.1 stratified by mutational class (CpG_Ti, nonCpG_Ti, Tv, and combined non-CpG) for pooled *PRRC2A* + *PRRC2B* compared against the pseudogenized paralog negative control *PRRC2C* (right of dotted line). Numbers above +2 STOP bars give exact observed/possible site counts: 0/12 non-CpG transitions, 0/23 transversions, 0/35 combined non-CpG sites (total allele count 0), and 2/7 CpG transitions (allele count 3) in *PRRC2A*+*PRRC2B*, versus 3/17 (17.6%) in *PRRC2C*. **b**, Ordered purifying-selection gradient among Frame-0-missense SNVs (+2 SYN *>* +2 MIS *>* +2 STOP) across non-CpG transitions and transversions in *PRRC2A*+*PRRC2B*, contrasted with the flat/unconstrained profile in *PRRC2C*. **c**, Mutation-class-stratified exact conditional MLE odds ratios and exact conditional 95% confidence intervals (derived from the convolved noncentral hypergeometric distribution without continuity hacks) across *PRRC2A* alone, *PRRC2B* alone, pooled *PRRC2A*+*PRRC2B*, and *PRRC2C* control (vertical dashed line at OR = 1.0; every *PRRC2A, PRRC2B*, and pooled *PRRC2A*+*PRRC2B* 95% CI lies strictly below 1.0). **d**, Domain-motif maps of *alt-PRRC2A* (130 aa) and *alt-PRRC2B* (142 aa) highlighting the three 500-My conserved sequence blocks (dark bands), all 23 ClinVar missense variants affecting Frame +2 (plum lollipops above), and C>T silent-Frame-0 / Frame-+2-nonsense switches (filled sage triangles: SpCas9-NGG or SpCas9-NG/SpRY-CBE sites free of Frame-0-missense bystanders, consisting of five strictly bystander-free sites plus *PRRC2A* R93* with only a synonymous +3C outside protospacer positions 4–8; open sage triangles: C>T sites carrying Frame-0-missense bystanders or lacking an NG/NGG PAM, recommended for prime editing or SpRY-CBE).

Holding Frame 0 strictly synonymous yields the cleanest test of purifying selection on Frame +2, because every site leaves the canonical *PRRC2A* or *PRRC2B* protein sequence unchanged (Fig. 3a). Across pooled *PRRC2A* and *PRRC2B*, zero of 35 possible non-CpG Frame-0-synonymous / Frame-+2-nonsense mutations appear in 807,162 individuals (0/12 non-CpG transitions and 0/23 transversions), compared with 94 of 533 non-stop Frame-0-synonymous sites (17.6%, one-sided Fisher exact *P* = 1.43 × 10^−3^). Even at hypermutable CpG transitions, where 89.3% of non-stop sites (25/28) are polymorphic in gnomAD v4.1, only 2 of 7 Frame-+2-nonsense sites are observed, at a combined allele count of 3 (exact Fisher *P* = 3.04 × 10^−3^). Combining all three mutational strata with an exact hypergeometric Cochran–Mantel–Haenszel (CMH) test confirms severe depletion of Frame-0-silent / Frame-+2-nonsense variants, with a Mantel–Haenszel common OR = 0.019, exact conditional MLE OR = 0.041 (95% CI 0.003–0.261), and exact one-sided *P* = 9.06 × 10^−6^. Excluding all *±*2 bp exon-boundary positions yields virtually identical results (exact *P* = 8.59 × 10^−6^; full two-sided and sensitivity tests in Supplementary Tables S3a,b and S6b).

This human purifying selection is not driven by a single locus or by the BAT2 exon sequence. Testing each paralog independently replicates the depletion in both *PRRC2A* (non-CpG 0/17 vs. 42/257, 3-stratum CMH OR = 0.021, exact *P* = 1.15 × 10^−3^) and *PRRC2B* (non-CpG 0/18 vs. 52/276, CMH OR = 0.017, exact *P* = 1.10 × 10^−2^; Fig. 3c). By contrast, the homologous exons of *PRRC2C* yield a null result, with 3 of 17 non-CpG Frame-+2-nonsense sites observed versus 53 of 232 non-stop sites (3-stratum CMH OR = 0.763, exact *P* = 0.490; Fig. 3a,c).

Independent corroboration comes from holding Frame 0 missense and ordering variants by Frame-+2 severity, from synonymous to missense to nonsense (Fig. 3b). In pooled *PRRC2A* and *PRRC2B*, variant observation rates drop monotonically across every stratum: among non-CpG transitions, rates fall from 38.7% for +2 synonymous sites to 27.2% for +2 missense and 10.0% for +2 nonsense (86/222, 53/195, and 3/30 sites). Transversions show the same decline, dropping from 14.8% to 11.2% to 4.0% (Supplementary Table S3a). Across all three mutational strata, exact CMH tests confirm purifying selection against both Frame-+2 missense mutations (OR = 0.645, exact *P* = 1.47 × 10^−3^) and Frame-+2 nonsense mutations (OR = 0.201, exact *P* = 5.34×10^−5^; Fig. 3b,c, Supplementary Table S3b), whereas *PRRC2C* shows no depletion for either class. Thus, both *alt-PRRC2A* and *alt-PRRC2B* remain actively constrained against nonsense and missense variation in contemporary human populations.

### 2.5 Constitutive splicing, 100%-conserved Kozak asymmetry, and an ancestral +2 uoORF define a candidate reinitiation architecture in *PRRC2A* and PRRC2B

How do scanning human ribosomes bypass the canonical Frame-0 start codon of *PRRC2A* and *PRRC2B* and reach an internal +2 ATG more than 250 nucleotides downstream? Two competing mechanisms could produce *alt-PRRC2A/B*: either an alternative splice isoform excises the Frame-0 start codon to expose the +2 ATG, or translation initiates directly on the canonical full-length mRNA via leaky scanning and uoORF-mediated reinitiation^27–29^.

To test the splicing hypothesis directly across human tissues, we queried all local positive-strand splice junctions spanning coding exons 1–6 of *PRRC2A* and *PRRC2B* across *∼* 19, 000 GTEx v8 RNA-seq runs in the recount3/Snaptron gtexv2 compilation^19,20^ (Fig. 4c; Supplementary Table S3c). Both genes are constitutively spliced in the canonical reading frame across virtually all tissues. In *PRRC2A*, the five canonical internal introns across coding exons 1–6 carry 1.12–1.52 million reads each, averaging 1.30 million across more than 19,050 runs, whereas the top alternative internal junction skipping coding exon 2 carries only 6,811 reads (0.52% of mean canonical plus alternative reads), and the top junction skipping coding exon 1 carries 7,369 reads (0.56%). Likewise, the five canonical internal introns of *PRRC2B* carry 319,296–657,965 reads each, averaging 534,897, compared with 5,655 reads (1.05%) for the top internal alternative junction and 505 reads (0.09%) skipping coding exon 1. Alternative splicing therefore cannot account for *alt-PRRC2A/B* expression.

**Figure 4.**
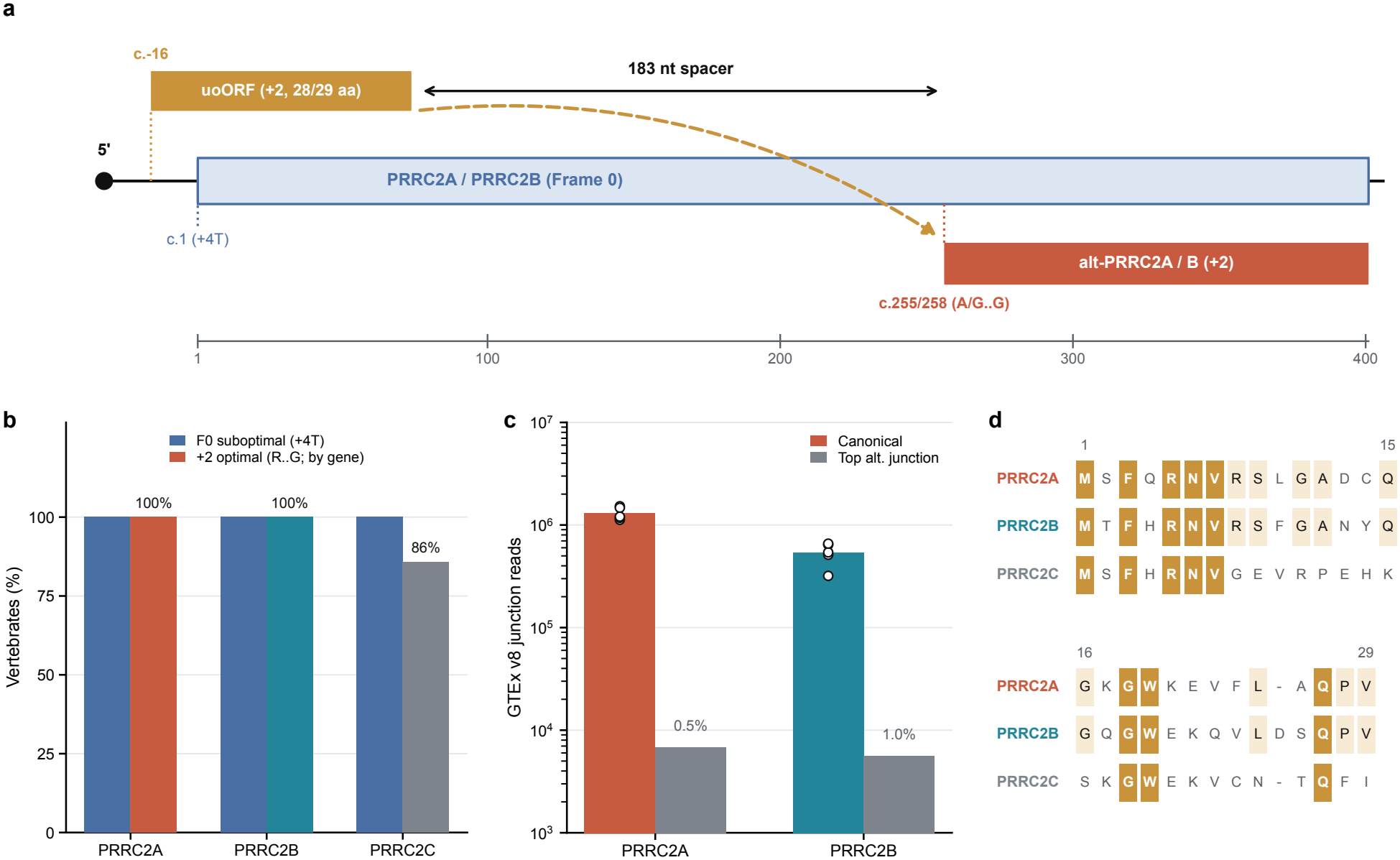
Candidate +2 uoORF reinitiation architecture, 100%-conserved Kozak asymmetry, and constitutive splicing in *PRRC2A* and *PRRC2B*. **a**, To-scale map of the 5’ leader and first 400 CDS nucleotides shared by *PRRC2A* and *PRRC2B* (1-based HGVS coordinates). A conserved +2 upstream overlapping ORF (uoORF, ochre) initiates at c.-16, translates across the suboptimal +4 T Frame-0 start codon (c.1, adequate G/ATG/T context), and terminates at TGA ending at c.71/c.74, leaving an exact 183 nt reinitiation spacer before the optimal [A/G]NNATGG start codon of *alt-PRRC2A/B* (c.255/c.258). **b**, Fraction of 100-way vertebrates retaining the suboptimal +4 T Frame-0 Kozak base (*PRRC2A* 98/98, *PRRC2B* 99/99, *PRRC2C* 100/100; slate blue) versus an optimal purine-at-*−*3 / G-at-+4 Kozak context among +2 ATG-bearing vertebrates (colored by paralog: terracotta *PRRC2A* 98/98, petrol teal *PRRC2B* 97/97 [97/98 covered], gray *PRRC2C* degraded to 60/70 [85.7%; 70/99 covered]). **c**, Log-scale GTEx v8 (recount3/Snaptron gtexv2) splice-junction read counts across *∼* 19, 000 RNA-seq runs comparing mean canonical coding Exon 1–6 internal introns (five corresponding introns per gene; individual introns shown as open circles) against the highest-abundance internal alternative junction (0.5% and 1.0% of mean canonical plus alternative reads, gray). **d**, Sequence alignment of the replicated GENCODE Phase I Ribo-seq +2 uoORF peptides across *PRRC2A* (c6riboseqorf41, 28 aa), *PRRC2B* (c9riboseqorf98, 29 aa), and *PRRC2C* (c1riboseqorf224, 28 aa); solid ochre tiles denote positions invariant across all three paralogs and light ochre tiles denote positions shared between *PRRC2A* and *PRRC2B*.

Instead, auditing the 5’ leader and GENCODE Phase I ribosome-profiling catalog^21^ uncovered a conserved candidate translational reinitiation architecture across the vertebrate *PRRC2* family (Fig. 4a,b,d). Although all three human paralogs retain a *−*3 purine at the canonical Frame-0 start codon to give an intermediate G/ATG/T context, every covered vertebrate in the 100-way alignment preserves a suboptimal T at the critical +4 Kozak position (98/98 in *PRRC2A*, 99/99 in *PRRC2B*, and 100/100 in *PRRC2C*). By contrast, the internal +2 start codons of *alt-PRRC2A* and *alt-PRRC2B* maintain a 100%-conserved optimal [A/G]NNATGG Kozak context^27^ across all +2 ATG-bearing vertebrates, whereas *PRRC2C* loses the ATG in 29/99 species and relaxes to 85.7% optimal context among the rest (Fig. 4b; Supplementary Table S6a).

Second, GENCODE Phase I ribosome profiling independently detects a replicated, actively translated 28–29 aa upstream overlapping ORF (uoORF) on all three human *PRRC2* transcripts: c6riboseqorf41 in *PRRC2A*, c9riboseqorf98 in *PRRC2B*, and c1riboseqorf224 in *PRRC2C* (Fig. 4d; coordinates in Supplementary Table S6a). All three uoORFs are homologous paralogs descended from before the 2R vertebrate duplications, and all three initiate at the exact same 1-based offset, c.-16, in Frame +2. Ribosomes initiating at this uoORF translate directly past the canonical Frame-0 start codon without recognizing it, terminate at a TGA stop codon ending at c.71 in *PRRC2A* or c.74 in *PRRC2B*, and leave an identically sized 183 nt spacer before the optimal [A/G]NNATGG start codon of *alt-PRRC2A/B* at c.255/c.258 (Fig. 4a). This 183 nt post-termination distance sits squarely inside the classic 150–250 nt window in which mammalian 40S subunits resume scanning past short-range intervening ATGs while reacquiring the eIF2 *·* GTP *·* Met-tRNA_i_ ternary complex to reinitiate downstream, as established for *ATF4*^28,29^. Because *PRRC2A, PRRC2B*, and *PRRC2C* themselves promote leaky scanning past uoORFs^12–14^, embedding this conserved uoORF-to-*alt-PRRC2* layout inside their own 5’ leaders suggests a testable cis-regulatory hypothesis coupling *PRRC2* leaky-scanning activity to the relative output of Frame-0 *PRRC2* versus Frame-+2 *alt-PRRC2*.

### 2.6 Clinical variant re-annotation and genomically audited knockout switches enable immediate genetic dissection in human cells

Because clinical pipelines annotate *PRRC2A* and *PRRC2B* solely in Frame 0, variants inside coding exons 2–6 are currently interpreted without awareness of *alt-PRRC2A* or *alt-PRRC2B*. Translating all 45 ClinVar SNVs^22^ within both dual-coding spans into Frame +2 revealed 23 variants that alter the *alt-PRRC2A* or *alt-PRRC2B* protein sequence (Fig. 3d; Supplementary Table S4). Notably, one variant classified as “Benign” in ClinVar while synonymous in Frame 0, *PRRC2A* c.636G>T (p.Gly212=), causes a p.Ala128Ser missense substitution in *alt-PRRC2A*. Another 21 Variants of Uncertain Significance and 1 unclassified variant alter both proteins simultaneously, including substitutions hitting the 500-My conserved central and C-terminal motif cores: *PRRC2A* c.499C>G in SRGIS, *PRRC2B* c.496T>A/G in PTVILL, and *PRRC2A* c.541A>G and c.547G>T in WRPGQGCQ (full ClinVar IDs and dual-frame translations in Supplementary Table S4).

Finally, to enable clean functional dissection of *alt-PRRC2A* and *alt-PRRC2B* in human cells without changing a single amino acid of Frame-0 *PRRC2A* or *PRRC2B*, we enumerated all 42 single-nucleotide substitutions across both dual-coding spans that are synonymous in Frame 0 while introducing a premature stop in Frame +2 (Fig. 3d; Supplementary Table S5). We audited every C>T candidate directly against hg38 genomic DNA, including intronic flanks, for NGG or NG PAMs across protospacer positions 4–8 and bystander cytosines within [*−*3 *…* + 3] (Table 1). Both paralogs carry a matched, strictly bystander-free Q4* switch, *PRRC2A* c.264C>T and *PRRC2B* c.267C>T, that truncates *alt-PRRC2A/B* before all three conserved motifs with an exact NG PAM at protospacer position 6 for SpCas9-NG/SpRY-CBE or prime editing. Both paralogs also carry a matched bystander-free canonical NGG-PAM CBE switch, *PRRC2A* c.540C>T (Q96*) and *PRRC2B* c.546C>T (Q97*), that ablates the C-terminal VVWARTKPPP motif, and *PRRC2B* carries an additional bystander-free Q44* SpCas9-NG-CBE switch at c.387C>T. By contrast, five TCC/CCC switches (*PRRC2A* R9*, Q11*, Q35*; *PRRC2B* Q14*, Q35*) carry adjacent *−*1 or *−*2 cytosine bystanders that would cause Frame-0 missense substitutions and therefore require prime editing or narrow-window CBE with clonal verification (Table 1).

**Table 1.**
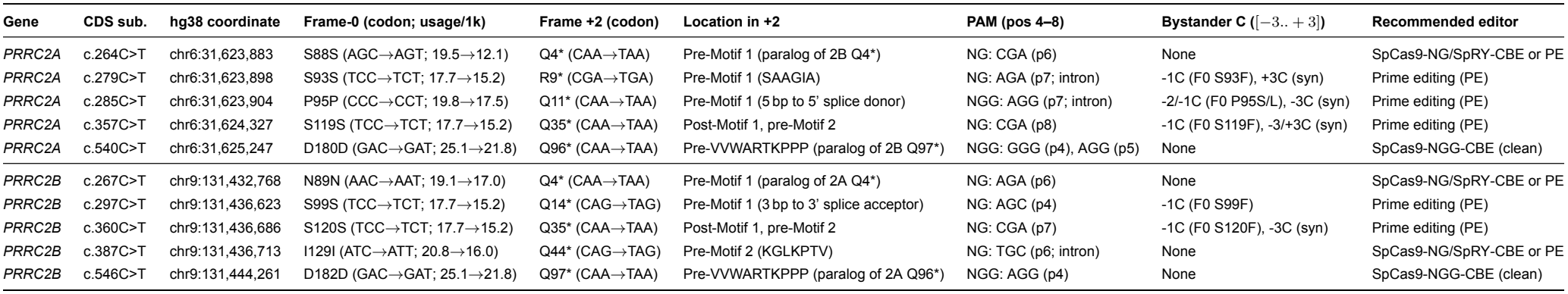
Genomically audited single-nucleotide knockout switches (C>T) in human *PRRC2A* (ENST00000376033.3) and *PRRC2B* (ENST00000357304.8) that truncate *alt-PRRC2A/B* without changing a single amino acid of Frame-0 *PRRC2A/B*. PAMs (protospacer positions 4–8, including intronic flanks) and [*−*3 *…* + 3] cytosine bystanders were verified directly against hg38 genomic DNA.

## 3. Discussion

### 3.1 PRRC2A and PRRC2B N-terminal BAT2 domain divergence from PRRC2C

Our findings here provide a suitable explanation for the inconsistencies observed within the human *PRRC2* gene family, both at the structural and sequence levels. Consistency between the C-terminal regions of the proteins is well established: *PRRC2A, PRRC2B*, and *PRRC2C* all contain RG-rich regions and interact with eIF3 and the molecular machines involved with stress granules^14^. However, in the N-terminal region, these similarities do not hold up. The described BAT2 region of approximately 200 residues is intrinsically disordered, lacking stable globular folds and containing differences in composition between *PRRC2C* and *PRRC2A*/*PRRC2B*^14^. But our finding that there is an overprinted dual-coding region within *PRRC2A* and *PRRC2B* explains the difference from *PRRC2C*: the nucleotide and amino acid sequence of *PRRC2C*’s BAT2 domain can vary freely because it has not been subject to dual-coding constraints for nearly half a billion years (since before 465 Mya), while the disordered polypeptide region of *PRRC2A* and *PRRC2B* is a structural area that maintains strong nucleotide-level constraints enforced by the additional overlaid Frame +2 protein.

The interesting thing about this evolutionary divergence is that it allows *PRRC2C* to function as a natural control against the evolutionary experimental groups in *PRRC2A*/*PRRC2B*. Each of the paralogs shares intrinsic properties, including similar exon and intron boundaries, upstream overlapping open reading frame positions, and splicing, a carryover from their paralogous descent from the same ancestor. Because *PRRC2C* acts as a control in this case for the length of exons, mutational environment, and codon usage, it is striking that our measured signatures in the +2 Frame region of *PRRC2A* and *PRRC2B* are absent in *PRRC2C*. These signatures, including removal of stop codons inside the overprinted region, strict amino acid maintenance within the +2 Frame, active purifying selection in humans, and more statistical evidence, provide a compelling case for our characterization of these regulatory genes.

### 3.2 A self-referential translational circuit inside the leaky-scanning regulators

The recently discovered properties of the *PRRC2* gene family may help to explain the translational mechanism by which the alternative peptides exist. The *PRRC2A, PRRC2B*, and *PRRC2C* genes have been shown to act in trans as regulating proteins to help preinitiation complexes skip uORFs^12,13^. This function allows the preinitiation complex to move further downstream and translate the main ORF encoded in the close region. Our analysis of the gene family mRNAs uncovers an actively translated uoORF in the +2 Frame which terminates at c.71–c.74 within the main coding sequence. This homologous uoORF terminates after a conserved Kozak sequence in the canonical Frame 0 (though it is a suboptimal +4 T Kozak sequence).

Additionally, the +2 uoORF terminates within the canonical mammalian reinitiation window that was characterized by studies in *ATF4*^28,29^, ending 183 nt before the optimal start codon sequence for *alt-PRRC2A* and *alt-PRRC2B* ([A/G]NNATGG). This architecture leads us to posit a regulatory switch, whereby high concentrations of *PRRC2* promote leaky scanning past the initial uoORFs by the regulatory proteins themselves, allowing ribosomes to start at the canonical *PRRC2* start codon (or continue to leak past it in some cases). On the other hand, with low levels of *PRRC2*, ribosomes translate the uoORF and bypass the overlapped canonical start codon before terminating at c.71/c.74; under cellular stress, slowed reacquisition of the ternary complex further causes resumed-scanning 40S subunits to scan past short-range intervening ATGs across the 183 nt spacer before reinitiating translation at the *alt-PRRC2A/B* region. We note that *PRRC2C* still maintains the +2 uoORF initiating upstream of the canonical start codon in Frame 0: the uoORF therefore potentially helps not only with shuttling the ribosome downstream to *alt-PRRC2A/B*, but also with performing autoregulatory control over *PRRC2* output across every paralog in the family.

### 3.3 Validation experimental roadmap and limitations of current work

We establish that *alt-PRRC2A* and *alt-PRRC2B* are real translated human proteins, 580-My-old, and are actively undergoing purifying selection against mutational variation through a combination of techniques, including comparative genomics, gnomAD v4.1 population genetics, PeptideAtlas detection of *alt-PRRC2A*, and GENCODE Ribo-seq. Despite this evidence in the evolutionary, genetic, and transcriptomic fields, we still believe there exists a need for further experimental verification in a few areas.

The primary point that needs to be investigated is the molecular interactions and mechanisms by which *alt-PRRC2A* and *alt-PRRC2B* act within the proteome once translated. We can infer from their genomic sequence that the peptides are basic and likely disordered without interactors. Sequence-informed homology did not immediately predict strong candidates for interactors by recognizing known functional domains; therefore proximity labeling experiments or co-IPs will be instrumental in elucidating their interactome. We believe this is important: currently, prior work targeting the *PRRC2A/B* genes could be confounded by phenotypic attributes that belong to the alternative frame proteins in reality. This could also be the case for some traits (neurodevelopmental and immune) attributed to the *PRRC2A* locus within chromosome 6 MHC class III.

We provide specific genomic targets (Table 1) to this end, in order to specifically interrogate the function of the alt-frame proteins compared to the canonical *PRRC2A/B* loci. We can decouple the functions of the protein in each frame by introducing Q4* mutants in *PRRC2A* at c.264C>T and *PRRC2B* at c.267C>T via base or prime editing (the region is free of bystander targets). We can additionally add a C-terminal epitope tag to the standard +2 peptide in order to help verify our proposed reinitiation mechanism, especially when additional mutations are introduced to the uoORF region. Finally, post-verification, we hope to incorporate HGNC gene symbols for *alt-PRRC2A* and *alt-PRRC2B* into the relevant databases (including variant databases) to certify that silent mutations in Frame 0 are not classified as benign when they disrupt the alternate-frame proteins.

## 4. Materials and Methods

### 4.1 Genome-wide 100-vertebrate dual-coding screen and database audit

Canonical human coding exon alignments across 100 vertebrates from knownCanonical.exonNuc.fa.gz on hg38, covering 23,183 transcripts, and cross-reference tables from kgXref.txt.gz were obtained from the UCSC Genome Browser^30^. Every canonical transcript was translated in Frames +1 and +2 across a balanced 32-vertebrate panel to identify internal stop-free spans of *≥* 50 codons conserved across vertebrate clades with localized excess 4D synonymous-site identity inside versus outside the candidate interval. Surviving multi-exon candidates were audited against GENCODE v46^23^, UniProtKB^24^, Ensembl Compara, PeptideAtlas/ProteomeXchange^25,26^, MMseqs2 against UniRef100^31^, InterPro/Pfam^32^, HGNC, NCBI Gene/RefSeq, GTEx v8/v10, PubMed, Europe PMC, and bioRxiv (locus identifiers in Supplementary Table S6a).

### 4.2 Deep metazoan evolutionary tracing

Orthologous *PRRC2*/*nocte* coding nucleotide sequences containing the N-terminal BAT2 domain were retrieved from NCBI RefSeq across protostomes (*Drosophila melanogaster*), hemichordates, echinoderms, cephalochordates, jawless vertebrates, and cartilaginous fish, bundled in data/metazoan_prrc2_cds.fa, and translated dynamically in all three forward reading frames across the homologous BAT2 core to score internal stop counts and conserved sequence motifs (all RefSeq mRNA and protein accessions in Supplementary Tables S2a and S6b). Candidate ray-finned fish BAT2–+2 fusion entries from sterlet and marine medaka were audited at the exon-coordinate level via Ensembl REST and NCBI GenPept records (Supplementary Table S6b).

### 4.3 Vertebrate non-stop-risk 4D selection, 5-frame stop-codon purging, and +2 amino-acid preservation

Comparative selection analyses were performed on a non-redundant 32-vertebrate reference panel (PANEL_32) spanning primates, rodents, carnivores, ungulates, marsupials, monotremes, birds, reptiles, amphibians, coelacanth, spotted gar, and teleosts, requiring *<* 55% alignment gaps across the full CDS and yielding *n* = 22 species for *PRRC2A, n* = 26 for *PRRC2B*, and *n* = 26 for *PRRC2C*, alongside the full 100-way alignment for stop-free census and Kozak conservation. Strict non-stop-risk 4D conservation was evaluated exclusively at aligned Frame-0 4D codons whose third nucleotide cannot create a Frame +2 stop codon in either human or the aligned vertebrate, because the following Frame-0 codon does not start with AA, AG, or GA. Sliding-window profiles were computed in 25-codon bins across codons 0–375 with species-level standard errors. Paired inside-versus-outside significance was assessed via exact paired Wilcoxon signed-rank tests using one value per species, corroborated by collapsing species into 8 independent vertebrate clades, and direct paralog contrasts against *PRRC2C* used Mann–Whitney *U* tests.

For the 5-frame stop-codon test (+1, +2, *−*0, *−*1, *−*2), we evaluated 1-based Frame-0 codons 85–214 in *PRRC2A*, 86–227 in *PRRC2B*, and 83–216 in *PRRC2C*, spanning from the Frame-0 codon containing the +2 start base through the last wholly internal codon across species with *<* 15% local gaps (*n* = 22, 25, and 22). This slice excludes only the partially overlapped terminal codons 215, 228, and 217, while the Frame-0 codons wholly contained within the +2 spans are 86–214, 87–227, and 84–216. Observed stop counts were compared within-gene against all four other alternative frames via paired Wilcoxon tests, and against a species-specific within-gene flanking-codon synonymous null (300 replicates per vertebrate, 1,000 for hg38) that resamples Frame-0 synonymous codons inside the overlap strictly from each species’ own flanking sequence outside [start *−* 10 *…* end + 10] while preserving exact Frame-0 amino-acid sequence. A 1,000-replicate within-window codon-bag permutation on hg38 further held exact local GC3 and codon composition constant. Direct +2 amino-acid preservation was measured across species with *≥* 10 divergent sites as the fraction of columns where the Frame-0 amino acid diverged from human while the overlapping +2 codons containing the mutated nucleotides remained identical to human, compared against *PRRC2C* via Mann–Whitney *U* tests.

### 4.4 Mutation-class-stratified gnomAD v4.1 purifying selection and ClinVar / editing-switch mapping

All exome and genome variants spanning the dual-coding exons of *PRRC2A, PRRC2B*, and *PRRC2C*, plus gene-level pLI/LOEUF constraints and QC filters, were retrieved from gnomAD v4.1^15,16^ via its GraphQL API and filtered strictly to QC-PASS variants, achieving 100% hg38 reference-base concordance across all 1,300 overlapping coding SNVs (query intervals and excluded AS_VQSR counts in Supplementary Table S6a). Every possible SNV within the internal +2 coding span, excluding the +2 start codon in *PRRC2A/B* and existing +2 reference stops in *PRRC2C*, was classified simultaneously by mutational class (CpG_Ti, nonCpG_Ti, and Tv), Frame-0 consequence, and Frame-+2 consequence; a sensitivity analysis excluded all *±*2 bp exon-boundary positions. Within-stratum comparisons used exact Fisher tests, and three-stratum summaries used exact hypergeometric-convolution Cochran–Mantel–Haenszel tests alongside unadjusted Mantel–Haenszel common odds ratios. For the Fig. 3c forest plot, point estimates and 95% confidence intervals were computed directly as exact conditional maximum-likelihood common odds ratios and exact conditional 95% intervals from the convolved noncentral hypergeometric distributions, eliminating continuity adjustments for zero-count strata.

Human splice-junction read support across 19,214 GTEx v8 dbGaP RNA-seq runs (vs. 17,382 QC-passed samples in the official GTEx v8 release) was queried via the recount3/Snaptron gtexv2 compilation^19,20^, bundled in data/gtex_v2_snaptron_junctions.json with exact coordinates for all five corresponding canonical introns spanning coding exons 1–6 in both paralogs. Translated upstream ORFs were extracted from the GENCODE Phase I Ribo-seq ORF catalog^21^ (GENCODE_Riboseq_ORFs.bed, hg38). ClinVar variants^22^ overlapping *PRRC2A* and *PRRC2B* coding exons 2–6 were retrieved via NCBI E-utilities and mapped directly onto Frame 0 and Frame +2. Single-nucleotide knockout switches were prioritized by strict Frame-0 synonymy, Frame-+2 premature stop generation, human Kazusa codon usage, and direct hg38 genomic sequence verification in data/hg38_prrc2_switch_flanks.json for NGG/NG PAM placement across protospacer positions 4–8 and [*−*3 *…* + 3] cytosine bystander consequences.

## 4.5 Data availability and competing interests

All multi-panel figures were generated programmatically from verified datasets using Matplotlib and Fignimble. All self-contained analysis scripts, compact raw alignment, metazoan CDS, hg38 flank, GTEx v8 (recount3/Snaptron gtexv2), and QC-PASS gnomAD v4.1 subsets, ClinVar and knockout switch tables, Fignimble figure scripts, and the compiled preprint are publicly available at https://github.com/koppikarp/prrc2-plus2-dualcoding. The author declares no competing interests.

### 4.6 Use of AI-assisted tools

Large language model tools (Gemini 4 Neon) were used at the author’s direction for exploratory screening, computational pipeline and figure-script generation, and initial manuscript drafting. The author independently verified all code, underlying datasets, statistical analyses, and scientific claims, and takes full responsibility for the content of the manuscript.

