## Supplementary Information for "An Uncharacterized 600-Million-Year-Old +2 Dual-Coding Gene Family Embedded Inside the Human Leaky-Scanning Regulators *PRRC2A* and *PRRC2B*"


Pratik Koppikar[1,*] | [1]University of Cambridge, Cambridge, United Kingdom | psk34@cam.ac.uk


Repository and raw datasets: https://github.com/koppikarp/prrc2-plus2-dualcoding

#### Contents



- **Supplementary Table S1:** Top 35 ranked candidates from the genome-wide 23,183-gene 100-vertebrate dual-coding screen.
- **Supplementary Table S2:** Deep metazoan evolutionary origin (10 animal lineages, 680 Myr) and complete Panel-32 / 100-way vertebrate comparative selection statistics.
- **Supplementary Table S3:** Complete gnomAD v4.1 (807,162 exomes/genomes, QC-PASS) mutation-class-stratified contingency tables, exact CMH/MLE odds ratios, and GTEx v8 (recount3/Snaptron gtexv2) splice-junction read counts (19,214 RNA-seq runs).
- **Supplementary Table S4:** Complete dual-frame re-annotation of all 45 ClinVar coding SNVs in *PRRC2A* and *PRRC2B* coding exons 2–6.
- **Supplementary Table S5:** Complete catalog of all 42 genomically audited single-nucleotide silent-Frame-0 / nonsense-Frame-+2 knockout switches across *PRRC2A* ($n = 22$) and *PRRC2B* ($n = 20$).
- **Supplementary Table S6:** Human locus and database stub identifiers, 5’-leader Kozak and uoORF coordinates, metazoan RefSeq mRNA/protein accession pairs, ray-finned fish gene-model audit, and secondary comparative and gnomAD v4.1 sensitivity analyses.

### Supplementary Table S1: Top 35 Hits From the 23,183-Gene 100-Vertebrate Screen

Raw uncurated top 35 hits across 23,183 canonical hg38 transcripts (3,904 deduplicated raw hits before filtering out single-exon ORFs, readthrough transcripts, and previously characterized overlapping genes). Multi-exon *PRRC2B* (rank 2) and *PRRC2A* (rank 29) are highlighted in bold.

| Rank | Gene / Transcript | Frame | Alt aa | 4D in | 4D out | $\Delta$4D | Stop-free | Structure | Score |
|---|---|---|---|---|---|---|---|---|---|
| 1 | ENSG00000260272 | +1 | 58 | 0.948 | 0.578 | +0.369 | 25/25 | 2 exons | 106.7 |
| 2 | **PRRC2B (ENST00000357304.8)** | +2 | 142 | 0.891 | 0.624 | +0.267 | 22/24 | 5 exons | 104.6 |
| 3 | RPL17-C18orf32 | +2 | 52 | 0.869 | 0.531 | +0.338 | 21/23 | Single-exon | 101.5 |
| 4 | OR5G3 | +2 | 195 | 0.815 | 0.568 | +0.247 | 17/20 | Single-exon | 101.5 |
| 5 | ATPAF2 | +1 | 56 | 0.941 | 0.652 | +0.289 | 17/21 | 3 exons | 95.9 |
| 6 | HSPH1 | +1 | 59 | 0.900 | 0.612 | +0.288 | 18/21 | 2 exons | 95.0 |
| 7 | ENSG00000255835 | +1 | 178 | 0.851 | 0.618 | +0.233 | 19/21 | 4 exons | 94.6 |
| 8 | SMG1 | +1 | 52 | 0.943 | 0.631 | +0.312 | 21/21 | 2 exons | 94.3 |
| 9 | ENSG00000251357 | +2 | 55 | 0.887 | 0.628 | +0.260 | 17/17 | 2 exons | 92.9 |
| 10 | ENSG00000281287 | +2 | 55 | 0.882 | 0.623 | +0.259 | 16/16 | 2 exons | 92.7 |
| 11 | SFMBT2 | +1 | 51 | 0.894 | 0.575 | +0.318 | 19/20 | 2 exons | 92.4 |
| 12 | WAC | +1 | 187 | 0.837 | 0.709 | +0.128 | 23/24 | 6 exons | 91.1 |
| 13 | ENSG00000256206 | +2 | 64 | 0.823 | 0.576 | +0.248 | 22/24 | 3 exons | 90.8 |
| 14 | RET | +1 | 79 | 0.795 | 0.582 | +0.212 | 19/25 | 2 exons | 90.8 |
| 15 | SLC43A2 | +1 | 55 | 0.924 | 0.657 | +0.267 | 18/22 | 3 exons | 90.2 |
| 16 | HMCN1 | +1 | 52 | 0.927 | 0.615 | +0.312 | 20/20 | Single-exon | 90.1 |
| 17 | LYSMD4 | +2 | 68 | 0.878 | 0.568 | +0.310 | 21/22 | 2 exons | 90.0 |
| 18 | ISY1-RAB43 | +2 | 55 | 0.914 | 0.603 | +0.311 | 19/23 | 2 exons | 89.8 |
| 19 | PLSCR3 | +1 | 53 | 0.966 | 0.713 | +0.253 | 25/25 | Single-exon | 89.5 |
| 20 | PLEKHM2 | +1 | 73 | 0.871 | 0.663 | +0.208 | 24/24 | Single-exon | 89.4 |
| 21 | ENST00000621137.1 | +2 | 69 | 0.796 | 0.509 | +0.287 | 11/13 | 3 exons | 88.6 |
| 22 | BPTF | +1 | 104 | 0.832 | 0.662 | +0.170 | 23/24 | 3 exons | 88.1 |
| 23 | PCNT | +1 | 55 | 0.904 | 0.600 | +0.304 | 13/13 | 2 exons | 88.0 |
| 24 | ENSG00000271810 | +1 | 251 | 0.980 | 0.911 | +0.069 | 20/24 | 8 exons | 87.9 |
| 25 | GOLGA8F | +1 | 51 | 0.850 | 0.487 | +0.363 | 9/13 | 2 exons | 87.5 |
| 26 | KIAA1217 | +1 | 82 | 0.794 | 0.586 | +0.209 | 17/22 | Single-exon | 87.3 |
| 27 | CCAR1 | +1 | 74 | 0.871 | 0.658 | +0.213 | 22/23 | 2 exons | 87.1 |
| 28 | MROH7-TTC4 | +2 | 54 | 0.951 | 0.755 | +0.196 | 14/14 | 2 exons | 86.9 |
| 29 | **PRRC2A (ENST00000454306.6)** | +2 | 130 | 0.900 | 0.689 | +0.210 | 20/21 | 5 exons | 86.8 |
| 30 | GOLGA8G | +1 | 51 | 0.836 | 0.482 | +0.353 | 9/13 | 2 exons | 86.8 |
| 31 | ENPP2 | +1 | 79 | 0.801 | 0.623 | +0.178 | 18/20 | 4 exons | 86.8 |
| 32 | PKP4 | +1 | 85 | 0.863 | 0.659 | +0.204 | 22/24 | 3 exons | 86.6 |
| 33 | ZNF326 | +1 | 84 | 0.963 | 0.792 | +0.171 | 20/21 | 2 exons | 86.6 |
| 34 | ENSG00000272822 | +2 | 50 | 0.868 | 0.590 | +0.279 | 11/14 | Single-exon | 85.9 |
| 35 | ENSG00000284461 | +1 | 52 | 0.978 | 0.766 | +0.211 | 16/21 | 3 exons | 85.9 |

### Supplementary Table S2: Metazoan Origin and Vertebrate Comparative Selection Audit

**Table S2a.** Deep evolutionary origin and paralog-specific loss of *alt-PRRC2* across 10 representative animal lineages spanning 680 million years (listing RefSeq coding mRNA NM_/XM_ accessions for non-human metazoans and Ensembl/UniProt identifiers for human).

| Taxon / Paralog | Clade | Mya | Transcript / Locus ID | +2 Stops | +1 Stops | +2 Status | Core 11-aa Motif |
|---|---|---|---|---|---|---|---|
| D. melanogaster (nocte) | Protostome (Arthropoda) | 680 | NM_001258685.2 | 4 | 4 | Lost/Absent | ----------- |
| S. kowalevskii (Acorn worm) | Hemichordata (Acorn worm) | 580 | XM_078009976.1 | 0 | 3 | Intact | STIWSWTKPKT |
| S. purpuratus (Sea urchin) | Echinodermata (Sea urchin) | 580 | XM_030997087.1 | 0 | 5 | Intact | GPVWTRTKSKT |
| B. floridae (Amphioxus) | Cephalochordata (Amphioxus) | 550 | XM_035827942.1 | 0 | 0 | Intact | AAIWPWTKPPP |
| P. marinus (Sea lamprey) | Agnatha (Sea lamprey) | 500 | XM_032946770.2 | 0 | 3 | Intact | RYVWARTKPPP |
| C. milii (Shark prrc2b) | Chondrichthyes (Elephant shark) | 465 | XM_042337680.1 | 0 | 5 | Intact | SVIWARTKPPP |
| C. milii (Shark prrc2c) | Chondrichthyes (Elephant shark) | 465 | XM_042335521.1 | 13 | 7 | Lost/Absent | ----------- |
| H. sapiens PRRC2A | Mammalia (Human) | 0 | ENSG00000289282 / A0A8I5QKQ9 | 0 | 1 | Intact | TVVWARTKPPP |
| H. sapiens PRRC2B | Mammalia (Human) | 0 | ENSG00000288841 / A0A8I5KXM2 | 0 | 8 | Intact | SVVWARTKPPP |
| H. sapiens PRRC2C | Mammalia (Human) | 0 | ENST00000338920.8 | 10 | 2 | Lost/Absent | ----------- |

**Table S2b.** Complete Panel-32 vertebrate comparative selection statistics comparing *PRRC2A* and *PRRC2B* against the pseudogenized paralog control *PRRC2C* (strict non-stop-risk 4D identity, 8-clade collapse, 5-frame stop purging vs. flanking-codon null and hg38 within-window codon-bag null, 100-way stop-free census, and +2 amino-acid preservation at Frame-0-divergent sites).

| Gene | $n_32$ | NSR-4D in / out ($\Delta$) | 1-s $P$ | 8-Clade $\Delta$ ($P$) | +2 Stops vs. null ($P$) | Codon-bag ($P$) | 100-way | +2 AA pres. |
|---|---|---|---|---|---|---|---|---|
| *PRRC2A* | 22 | 0.874 / 0.613 ($+0.262$) | $2.38 \times 10^{-7}$ | $+0.259$ (0.0039) | 0.05 vs. 6.15 ($2.38 \times 10^{-7}$) | 0 vs. 4.61 (0.0020) | 74/84 | 28.8% |
| *PRRC2B* | 26 | 0.868 / 0.570 ($+0.298$) | $1.49 \times 10^{-8}$ | $+0.289$ (0.0039) | 0.08 vs. 5.97 ($2.98 \times 10^{-8}$) | 0 vs. 4.19 (0.0040) | 94/98 | 53.5% |
| *PRRC2C* | 26 | 0.702 / 0.579 ($+0.123$) | $1.49 \times 10^{-8}$ | $+0.121$ (0.0039) | 9.91 vs. 11.02 (0.0095) | 10 vs. 12.49 (0.1349) | 0/85 | 8.3% |

### Supplementary Table S3: gnomAD v4.1 Constraint and GTEx v8 Splice-Junction Audit

**Table S3a.** Mutation-class-stratified observed/possible QC-PASS SNV counts in gnomAD v4.1 (807,162 exomes and genomes) holding Frame-0 consequence strictly constant.

| Cohort | Stratum | F0-syn / +2 non-STOP | F0-syn / +2 STOP | F0-mis / +2 SYN | F0-mis / +2 MIS | F0-mis / +2 STOP |
|---|---|---|---|---|---|---|
| PRRC2A | CpG Ti | 12/14 | 1/5 (AC=1) | 14/14 | 11/12 | 0/0 |
| PRRC2A | non-CpG Ti | 27/106 | 0/6 (AC=0) | 46/105 | 22/90 | 1/16 |
| PRRC2A | Tv | 15/151 | 0/11 (AC=0) | 23/151 | 51/411 | 1/20 |
| PRRC2B | CpG Ti | 13/14 | 1/2 (AC=2) | 15/15 | 4/5 | 0/0 |
| PRRC2B | non-CpG Ti | 38/126 | 0/6 (AC=0) | 40/117 | 31/105 | 2/14 |
| PRRC2B | Tv | 14/150 | 0/12 (AC=0) | 20/140 | 48/472 | 1/30 |
| Pooled A+B | CpG Ti | 25/28 | 2/7 (AC=3) | 29/29 | 15/17 | 0/0 |
| Pooled A+B | non-CpG Ti | 65/232 | 0/12 (AC=0) | 86/222 | 53/195 | 3/30 |
| Pooled A+B | Tv | 29/301 | 0/23 (AC=0) | 43/291 | 99/883 | 2/50 |
| Pooled A+B (no $\pm 2$ bp) | CpG Ti | 25/28 | 2/7 (AC=3) | 29/29 | 15/17 | 0/0 |
| Pooled A+B (no $\pm 2$ bp) | non-CpG Ti | 63/220 | 0/12 (AC=0) | 83/214 | 52/187 | 3/26 |
| Pooled A+B (no $\pm 2$ bp) | Tv | 28/295 | 0/23 (AC=0) | 43/287 | 94/833 | 1/46 |
| PRRC2C (neg. ctrl) | CpG Ti | 1/1 | 0/0 (AC=0) | 2/2 | 1/1 | 0/0 |
| PRRC2C (neg. ctrl) | non-CpG Ti | 34/115 | 3/7 (AC=3) | 42/108 | 39/96 | 6/22 |
| PRRC2C (neg. ctrl) | Tv | 19/117 | 0/10 (AC=0) | 9/107 | 64/433 | 1/35 |

**Table S3b.** Three-stratum exact hypergeometric Cochran–Mantel–Haenszel (CMH) tests and exact conditional MLE odds ratios with exact conditional 95% confidence intervals (zero continuity hacks).

| Cohort | Contrast | MH OR | Exact MLE OR | Exact 95% CI | Exact 1-s $P$ | Exact 2-s $P$ |
|---|---|---|---|---|---|---|
| PRRC2A | F0-syn: +2 STOP vs. non-STOP | 0.021 | 0.043 | [0.001, 0.458] | 0.0011 | 0.0019 |
| PRRC2A | F0-mis: +2 MIS vs. +2 SYN | 0.584 | 0.591 | [0.394, 0.890] | 0.0056 | 0.0104 |
| PRRC2A | F0-mis: +2 STOP vs. +2 SYN | 0.150 | 0.138 | [0.015, 0.582] | 0.0011 | 0.0022 |
| PRRC2B | F0-syn: +2 STOP vs. non-STOP | 0.017 | 0.060 | [0.001, 0.779] | 0.0110 | 0.0176 |
| PRRC2B | F0-mis: +2 MIS vs. +2 SYN | 0.722 | 0.719 | [0.475, 1.097] | 0.0652 | 0.1172 |
| PRRC2B | F0-mis: +2 STOP vs. +2 SYN | 0.266 | 0.271 | [0.051, 0.919] | 0.0160 | 0.0300 |
| Pooled A+B | F0-syn: +2 STOP vs. non-STOP | 0.019 | 0.041 | [0.003, 0.261] | $9.06 \times 10^{-6}$ | $1.28 \times 10^{-5}$ |
| Pooled A+B | F0-mis: +2 MIS vs. +2 SYN | 0.645 | 0.647 | [0.486, 0.864] | 0.0015 | 0.0027 |
| Pooled A+B | F0-mis: +2 STOP vs. +2 SYN | 0.201 | 0.199 | [0.061, 0.510] | $5.34 \times 10^{-5}$ | $1.16 \times 10^{-4}$ |
| Pooled A+B (no $\pm 2$ bp) | F0-syn: +2 STOP vs. non-STOP | 0.019 | 0.041 | [0.003, 0.259] | $8.59 \times 10^{-6}$ | $1.23 \times 10^{-5}$ |
| Pooled A+B (no $\pm 2$ bp) | F0-mis: +2 MIS vs. +2 SYN | 0.651 | 0.653 | [0.488, 0.875] | 0.0020 | 0.0039 |
| Pooled A+B (no $\pm 2$ bp) | F0-mis: +2 STOP vs. +2 SYN | 0.172 | 0.177 | [0.045, 0.498] | $6.58 \times 10^{-5}$ | $1.04 \times 10^{-4}$ |
| PRRC2C (neg. ctrl) | F0-syn: +2 STOP vs. non-STOP | 0.763 | 0.775 | [0.135, 3.010] | 0.4905 | 1.0000 |
| PRRC2C (neg. ctrl) | F0-mis: +2 MIS vs. +2 SYN | 1.355 | 1.341 | [0.859, 2.122] | 0.9280 | 0.2033 |
| PRRC2C (neg. ctrl) | F0-mis: +2 STOP vs. +2 SYN | 0.510 | 0.517 | [0.178, 1.324] | 0.1014 | 0.1588 |

**Table S3c.** GTEx v8 (recount3/Snaptron gtexv2) splice-junction read support across 19,214 human RNA-seq runs from dbGaP GTEx v8 accessions (versus 17,382 QC-passed samples in the official release) for all five canonical coding Exon 1–6 introns and highest-abundance alternative junctions.

| Gene | Junction Type | hg38 Intron Coordinates | Total Reads | Runs |
|---|---|---|---|---|
| *PRRC2A* | Canonical Intron 1-2 | chr6:31,622,902-31,623,731 | 1,522,878 | 19,061 |
| *PRRC2A* | Canonical Intron 2-3 | chr6:31,623,910-31,624,260 | 1,472,297 | 19,063 |
| *PRRC2A* | Canonical Intron 3-4 | chr6:31,624,361-31,624,449 | 1,123,075 | 19,059 |
| *PRRC2A* | Canonical Intron 4-5 | chr6:31,624,523-31,625,170 | 1,173,646 | 19,066 |
| *PRRC2A* | Canonical Intron 5-6 | chr6:31,625,315-31,625,459 | 1,206,296 | 19,060 |
| *PRRC2A* | Top internal alt. junction | chr6:31,622,902-31,624,260 | 6,811 | 4,279 |
| *PRRC2A* | Top Exon-1-skipping junction | chr6:31,620,859-31,623,731 | 7,369 | 5,233 |
| *PRRC2B* | Canonical Intron 1-2 | chr9:131,430,260-131,432,616 | 319,296 | 18,703 |
| *PRRC2B* | Canonical Intron 2-3 | chr9:131,432,795-131,436,619 | 512,851 | 18,944 |
| *PRRC2B* | Canonical Intron 3-4 | chr9:131,436,723-131,438,988 | 643,304 | 18,976 |
| *PRRC2B* | Canonical Intron 4-5 | chr9:131,439,062-131,444,184 | 541,069 | 18,938 |
| *PRRC2B* | Canonical Intron 5-6 | chr9:131,444,329-131,446,400 | 657,965 | 18,983 |
| *PRRC2B* | Top internal alt. junction | chr9:131,436,896-131,438,988 | 5,655 | 3,898 |
| *PRRC2B* | Top Exon-1-skipping junction | chr9:131,394,264-131,432,616 | 505 | 445 |

### Supplementary Table S4: Complete Re-Annotation of All 45 ClinVar SNVs in Exons 2–6

All 45 ClinVar coding SNVs falling within the dual-coding spans of human *PRRC2A* and *PRRC2B*. Variants altering the *alt-PRRC2A/B* protein sequence ($n = 23$) are highlighted in bold.

| Gene | ClinVar ID | HGVS c. | ClinVar Significance | Frame-0 Effect | Frame-+2 Effect | +2 Pos |
|---|---|---|---|---|---|---|
| *PRRC2A* | 3219591 | c.314C>T | Uncertain significance | P105L (MIS) | A20A (SYN) | 20 |
| *PRRC2A* | 3059974 | c.317C>T | Benign | P106L (MIS) | A21A (SYN) | 21 |
| *PRRC2A* | 2353247 | c.335C>A | Uncertain significance | P112Q (MIS) | A27A (SYN) | 27 |
| *PRRC2A* | 4145414 | c.347C>T | Uncertain significance | T116M (MIS) | D31D (SYN) | 31 |
| *PRRC2A* | 3426122 | c.413G>A | Uncertain significance | G138E (MIS) | R53R (SYN) | 53 |
| *PRRC2A* | 4325582 | c.412G>A | Unknown | G138R (MIS) | **R53Q (MIS)** | 53 |
| *PRRC2A* | 3219601 | c.415G>A | Uncertain significance | V139I (MIS) | **G54D (MIS)** | 54 |
| *PRRC2A* | 3219604 | c.433G>A | Uncertain significance | A145T (MIS) | **S60N (MIS)** | 60 |
| *PRRC2A* | 4572637 | c.438C>A | Uncertain significance | S146R (MIS) | **R62S (MIS)** | 62 |
| *PRRC2A* | 3050606 | c.488C>T | Benign | S163L (MIS) | V78V (SYN) | 78 |
| *PRRC2A* | 3783876 | c.499C>G | Uncertain significance | R167G (MIS) | **S82W (MIS)** | 82 |
| *PRRC2A* | 4145449 | c.512C>T | Uncertain significance | P171L (MIS) | S86S (SYN) | 86 |
| *PRRC2A* | 2325756 | c.541A>G | Uncertain significance | K181E (MIS) | **Q96R (MIS)** | 96 |
| *PRRC2A* | 2457238 | c.545C>G | Uncertain significance | A182G (MIS) | G97G (SYN) | 97 |
| *PRRC2A* | 2401614 | c.547G>T | Uncertain significance | A183S (MIS) | **C98F (MIS)** | 98 |
| *PRRC2A* | 2522928 | c.575C>T | Uncertain significance | S192L (MIS) | V107V (SYN) | 107 |
| *PRRC2A* | 3219616 | c.599G>A | Uncertain significance | R200H (MIS) | P115P (SYN) | 115 |
| *PRRC2A* | 2277970 | c.608A>T | Uncertain significance | N203I (MIS) | **K118N (MIS)** | 118 |
| *PRRC2A* | 4572663 | c.613A>G | Uncertain significance | T205A (MIS) | **Y120C (MIS)** | 120 |
| *PRRC2A* | 3056017 | c.636G>T | Benign | G212G (SYN) | **A128S (MIS)** | 128 |
| *PRRC2A* | 3219621 | c.637C>T | Uncertain significance | R213C (MIS) | **A128V (MIS)** | 128 |
| *PRRC2A* | 3938868 | c.638G>A | Uncertain significance | R213H (MIS) | A128A (SYN) | 128 |
| *PRRC2B* | 4572666 | c.274G>T | Uncertain significance | D92Y (MIS) | **G6V (MIS)** | 6 |
| *PRRC2B* | 3219648 | c.299G>C | Uncertain significance | S100T (MIS) | **Q14H (MIS)** | 14 |
| *PRRC2B* | 3938898 | c.311C>G | Uncertain significance | S104C (MIS) | L18L (SYN) | 18 |
| *PRRC2B* | 3426167 | c.320C>T | Uncertain significance | P107L (MIS) | A21A (SYN) | 21 |
| *PRRC2B* | 2383307 | c.332C>T | Uncertain significance | P111L (MIS) | A25A (SYN) | 25 |
| *PRRC2B* | 4145515 | c.332C>A | Uncertain significance | P111Q (MIS) | A25A (SYN) | 25 |
| *PRRC2B* | 3426150 | c.338C>G | Uncertain significance | P113R (MIS) | A27A (SYN) | 27 |
| *PRRC2B* | 3219655 | c.374C>T | Uncertain significance | P125L (MIS) | T39T (SYN) | 39 |
| *PRRC2B* | 4572678 | c.394G>A | Uncertain significance | E132K (MIS) | **G46E (MIS)** | 46 |
| *PRRC2B* | 3938909 | c.488G>A | Uncertain significance | R163Q (MIS) | P77P (SYN) | 77 |
| *PRRC2B* | 2218317 | c.496T>G | Uncertain significance | S166A (MIS) | **I80S (MIS)** | 80 |
| *PRRC2B* | 3426163 | c.496T>A | Uncertain significance | S166T (MIS) | **I80N (MIS)** | 80 |
| *PRRC2B* | 4145531 | c.506C>T | Uncertain significance | P169L (MIS) | S83S (SYN) | 83 |
| *PRRC2B* | 3938910 | c.530C>T | Uncertain significance | A177V (MIS) | S91S (SYN) | 91 |
| *PRRC2B* | 3426134 | c.560A>T | Uncertain significance | E187V (MIS) | **R101S (MIS)** | 101 |
| *PRRC2B* | 3219670 | c.568G>A | Uncertain significance | V190I (MIS) | **R104H (MIS)** | 104 |
| *PRRC2B* | 3938894 | c.581C>T | Uncertain significance | S194L (MIS) | V108V (SYN) | 108 |
| *PRRC2B* | 4572708 | c.593G>A | Uncertain significance | G198E (MIS) | R112R (SYN) | 112 |
| *PRRC2B* | 3938917 | c.637G>A | Uncertain significance | G213S (MIS) | **R127Q (MIS)** | 127 |
| *PRRC2B* | 2264936 | c.649A>C | Uncertain significance | I217L (MIS) | **H131P (MIS)** | 131 |
| *PRRC2B* | 2402049 | c.649A>G | Uncertain significance | I217V (MIS) | **H131R (MIS)** | 131 |
| *PRRC2B* | 4840619 | c.667C>A | Uncertain significance | L223M (MIS) | **S137Y (MIS)** | 137 |
| *PRRC2B* | 4145498 | c.682A>G | Uncertain significance | T228A (MIS) | **N142S (MIS)** | 142 |

### Supplementary Table S5: All 42 Single-Nucleotide Silent-Frame-0 / Nonsense-+2 Switches

Complete enumeration of every single-nucleotide substitution across human *PRRC2A* ($n = 22$) and *PRRC2B* ($n = 20$) that is strictly synonymous in Frame 0 while introducing a premature stop codon in Frame +2, audited directly against hg38 genomic DNA (including intronic flanks).

| Gene | CDS Sub. | hg38 Pos. | Ex. | Frame-0 (usage) | +2 | PAM (p4–8) | Bystanders | Editor |
|---|---|---|---|---|---|---|---|---|
| *PRRC2A* | c.261A>T | chr6:31,623,880 | Ex2 | A87A (15.8→18.4) | K3* | – | N/A | PE / HDR |
| *PRRC2A* | c.264C>T | chr6:31,623,883 | Ex2 | S88S (19.5→12.1) | Q4* | NG:CGA(p6) | **None** | SpCas9-NG/SpRY CBE (clean; PAM CGA @ pos 6) |
| *PRRC2A* | c.279C>T | chr6:31,623,898 | Ex2 | S93S (17.7→15.2) | R9* | NG:AGA(p7) | -1C(MIS), +3C(SYN) | Prime Editing (C>T has F0-mis bystander) |
| *PRRC2A* | c.285C>T | chr6:31,623,904 | Ex2 | P95P (19.8→17.5) | Q11* | NGG:AGG(p7), NG:GGC(p6) | -3C(SYN), -2C(MIS), -1C(MIS) | Prime Editing (C>T has F0-mis bystander) |
| *PRRC2A* | c.294C>T | chr6:31,624,264 | Ex3 | S98S (17.7→15.2) | R14* | NG:AGC(p4) | -1C(MIS) | Prime Editing (C>T has F0-mis bystander) |
| *PRRC2A* | c.318G>T | chr6:31,624,288 | Ex3 | P106P (6.9→17.5) | G22* | – | N/A | PE / HDR |
| *PRRC2A* | c.357C>T | chr6:31,624,327 | Ex3 | S119S (17.7→15.2) | Q35* | NG:CGA(p8) | -3C(SYN), -1C(MIS), +3C(SYN) | Prime Editing (C>T has F0-mis bystander) |
| *PRRC2A* | c.366G>T | chr6:31,624,336 | Ex3 | P122P (6.9→17.5) | E38* | – | N/A | PE / HDR |
| *PRRC2A* | c.387C>T | chr6:31,624,357 | Ex3 | P129P (19.8→17.5) | R45* | NGG:TGG(p4) | -3C(SYN), -2C(MIS), -1C(MIS) | Prime Editing (C>T has F0-mis bystander) |
| *PRRC2A* | c.408A>T | chr6:31,624,467 | Ex4 | P136P (16.9→17.5) | K52* | – | N/A | PE / HDR |
| *PRRC2A* | c.417A>T | chr6:31,624,476 | Ex4 | V139V (7.1→11.0) | K55* | – | N/A | PE / HDR |
| *PRRC2A* | c.435C>T | chr6:31,624,494 | Ex4 | A145A (27.7→18.4) | Q61* | NG:AGC(p6), NG:GGA(p8) | -1C(MIS), +3C(SYN) | Prime Editing (C>T has F0-mis bystander) |
| *PRRC2A* | c.459A>T | chr6:31,624,518 | Ex4 | G153G (16.5→10.8) | R69* | – | N/A | PE / HDR |
| *PRRC2A* | c.468A>T | chr6:31,625,175 | Ex5 | G156G (16.5→10.8) | K72* | – | N/A | PE / HDR |
| *PRRC2A* | c.477A>T | chr6:31,625,184 | Ex5 | S159S (12.2→15.2) | K75* | – | N/A | PE / HDR |
| *PRRC2A* | c.499C>A | chr6:31,625,206 | Ex5 | R167R (6.2→12.2) | S82* | – | N/A | PE / HDR |
| *PRRC2A* | c.501A>T | chr6:31,625,208 | Ex5 | R167R (6.2→4.5) | R83* | – | N/A | PE / HDR |
| *PRRC2A* | c.531C>T | chr6:31,625,238 | Ex5 | G177G (22.2→10.8) | R93* | NG:TGC(p6) | +3C(SYN) | SpCas9-NG/SpRY CBE (clean; PAM TGC @ pos 6) |
| *PRRC2A* | c.540C>T | chr6:31,625,247 | Ex5 | D180D (25.1→21.8) | Q96* | NGG:GGG(p4), NGG:AGG(p5) | **None** | SpCas9-NGG CBE (clean; PAM GGG @ pos 4) |
| *PRRC2A* | c.549C>T | chr6:31,625,256 | Ex5 | A183A (27.7→18.4) | Q99* | NG:TGC(p6) | -1C(MIS) | Prime Editing (C>T has F0-mis bystander) |
| *PRRC2A* | c.567C>T | chr6:31,625,274 | Ex5 | A189A (27.7→18.4) | R105* | NGG:GGG(p8), NG:GGC(p7) | -1C(MIS) | Prime Editing (C>T has F0-mis bystander) |
| *PRRC2A* | c.591A>T | chr6:31,625,298 | Ex5 | P197P (16.9→17.5) | K113* | – | N/A | PE / HDR |
| *PRRC2B* | c.264A>T | chr9:131,432,765 | Ex2 | A88A (15.8→18.4) | K3* | – | N/A | PE / HDR |
| *PRRC2B* | c.267C>T | chr9:131,432,768 | Ex2 | N89N (19.1→17.0) | Q4* | NG:AGA(p6) | **None** | SpCas9-NG/SpRY CBE (clean; PAM AGA @ pos 6) |
| *PRRC2B* | c.288A>T | chr9:131,432,789 | Ex2 | P96P (16.9→17.5) | K11* | – | N/A | PE / HDR |
| *PRRC2B* | c.297C>T | chr9:131,436,623 | Ex3 | S99S (17.7→15.2) | Q14* | NG:AGC(p4) | -1C(MIS) | Prime Editing (C>T has F0-mis bystander) |
| *PRRC2B* | c.321G>T | chr9:131,436,647 | Ex3 | P107P (6.9→17.5) | G22* | – | N/A | PE / HDR |
| *PRRC2B* | c.360C>T | chr9:131,436,686 | Ex3 | S120S (17.7→15.2) | Q35* | NG:CGA(p7) | -3C(SYN), -1C(MIS) | Prime Editing (C>T has F0-mis bystander) |
| *PRRC2B* | c.387C>T | chr9:131,436,713 | Ex3 | I129I (20.8→16.0) | Q44* | NG:TGC(p6), NG:GGT(p8) | **None** | SpCas9-NG/SpRY CBE (clean; PAM TGC @ pos 6) |
| *PRRC2B* | c.402A>T | chr9:131,438,994 | Ex4 | T134T (15.1→13.1) | K49* | – | N/A | PE / HDR |
| *PRRC2B* | c.423A>T | chr9:131,439,015 | Ex4 | P141P (16.9→17.5) | K56* | – | N/A | PE / HDR |
| *PRRC2B* | c.441G>T | chr9:131,439,033 | Ex4 | L147L (39.6→13.2) | E62* | – | N/A | PE / HDR |
| *PRRC2B* | c.447A>T | chr9:131,439,039 | Ex4 | G149G (16.5→10.8) | K64* | – | N/A | PE / HDR |
| *PRRC2B* | c.462C>T | chr9:131,439,054 | Ex4 | H154H (15.1→10.9) | R69* | NG:CGC(p6), NG:TGC(p8) | -2C(MIS) | Prime Editing (C>T has F0-mis bystander) |
| *PRRC2B* | c.483A>T | chr9:131,444,198 | Ex5 | S161S (12.2→15.2) | K76* | – | N/A | PE / HDR |
| *PRRC2B* | c.507C>T | chr9:131,444,222 | Ex5 | P169P (19.8→17.5) | R84* | NG:TGA(p4), NG:CGC(p7) | -2C(MIS), -1C(MIS) | Prime Editing (C>T has F0-mis bystander) |
| *PRRC2B* | c.525G>T | chr9:131,444,240 | Ex5 | L175L (39.6→13.2) | E90* | – | N/A | PE / HDR |
| *PRRC2B* | c.546C>T | chr9:131,444,261 | Ex5 | D182D (25.1→21.8) | Q97* | NGG:AGG(p4) | **None** | SpCas9-NGG CBE (clean; PAM AGG @ pos 4) |
| *PRRC2B* | c.555C>T | chr9:131,444,270 | Ex5 | G185G (22.2→10.8) | Q100* | – | **None** | SpRY-CBE / Prime Editing (no NG/NGG PAM in pos 4-8) |
| *PRRC2B* | c.597A>T | chr9:131,444,312 | Ex5 | P199P (16.9→17.5) | K114* | – | N/A | PE / HDR |
| *PRRC2B* | c.621A>T | chr9:131,446,408 | Ex6 | T207T (15.1→13.1) | K122* | – | N/A | PE / HDR |
| *PRRC2B* | c.669G>T | chr9:131,446,456 | Ex6 | L223L (39.6→13.2) | E138* | – | N/A | PE / HDR |

### Supplementary Table S6: Locus Identifiers, Translational Architecture, and Sensitivity Analyses

**Table S6a.** Complete human *PRRC2* locus, database stub, gnomAD v4.1 query, and 5’-leader translational-architecture coordinates.

| Feature | *PRRC2A* / *alt-PRRC2A* | *PRRC2B* / *alt-PRRC2B* | *PRRC2C* (Neg. Ctrl) |
|---|---|---|---|
| Canonical transcript (hg38) | ENST00000376033.3 (chr6 MHC III; screen rank 29 via ENST00000454306.6) | ENST00000357304.8 (chr9; raw screen rank 2) | ENST00000338920.8 (chr1) |
| Dual-coding span (1-based HGVS) | c.255--c.644 (exons 2–6; 130 aa) | c.258--c.683 (exons 2–6; 142 aa) | c.249--c.650 (exons 2–5; 10 +2 stops) |
| Frame-0 codon overlap | Codons 85–215 (5-frame slice 85–214; wholly internal 86–214) | Codons 86–228 (5-frame slice 86–227; wholly internal 87–227) | Codons 83–217 (5-frame slice 83–216; wholly internal 84–216) |
| Conserved +2 sequence motifs | SAAGIAATAGFT; KGIKPTVTILSRGIS; WRPGQG...VVWARTKPPP | SAAGVAAAAGFA; KGLKPTVILLSRGIS; WRAGQG...VVWARTKPPP | Pseudogenized (10 internal stops) |
| GENCODE / UniProt stub | ENSG00000289282 / ENST00000687518.1 / A0A8I5QKQ9 (PE=1; mouse *Prrc2a* ortholog ENSMUSG00000144229, chr17) | ENSG00000288841 / ENST00000691540.1 / A0A8I5KXM2 (PE=4; no mouse *Prrc2b* model; Compara links to mouse *Prrc2a* ENSMUSG00000144229) | None (non-coding in +2) |
| gnomAD v4.1 query region | chr6:31,623,730--31,626,100 | chr9:131,432,600--131,446,700 | chr1:171,513,001--171,517,814 |
| Host constraint / concordance | pLI = 1.00, LOEUF = 0.326; 503/503 SNVs (2 AS_VQSR fail excluded) | pLI = 1.00, LOEUF = 0.343; 412/412 SNVs (1 AS_VQSR fail excluded) | 385/385 SNVs (3 AS_VQSR fail excluded) |
| Frame-0 Kozak / 100-way $+4$ T | AGCGCAATGTCC (G/ATG/T; 98/98 $+4$ T) | ATCGCAATGTCC (G/ATG/T; 99/99 $+4$ T) | ACCGAAATGTCG (G/ATG/T; 100/100 $+4$ T) |
| +2 Kozak (100-way ATG-bearing) | 98/98 A/ATG/G (100% optimal) | 97/97 R/ATG/G (53 A, 44 G; 97/98 covered) | 60/70 optimal (85.7%; 29/99 lack ATG) |
| GENCODE Ribo-seq uoORF (1-based) | c6riboseqorf41 (28 aa)<br>chr6:31,622,774--31,622,860 | c9riboseqorf98 (29 aa)<br>chr9:131,430,129--131,430,218 | c1riboseqorf224 (28 aa)<br>chr1:171,512,073--171,512,159 |
| uoORF stop, spacer, mid-ATGs | Stop ends c.71; 183 nt spacer (c.72--c.254); 4 mid-ATGs | Stop ends c.74; 183 nt spacer (c.75--c.257); 2 mid-ATGs | Ancestral c.-16 uoORF retained (stop ends c.71) |

**Table S6b.** Metazoan RefSeq mRNA/protein accession pairs, ray-finned fish fusion audit, and secondary comparative, gnomAD v4.1, and GTEx v8 sensitivity checks.

| Category | Verified Details and Sensitivity Results |
|---|---|
| Metazoan RefSeq mRNA / protein pairs | *Drosophila melanogaster nocte*: NM_001258685.2 / NP_001245614.1; *Saccoglossus kowalevskii*: XM_078009976.1 / XP_077866102.1; *Strongylocentrotus purpuratus*: XM_030997087.1 / XP_030852947.1; *Branchiostoma floridae*: XM_035827942.1 / XP_035683835.1; *Petromyzon marinus*: XM_032946770.2 / XP_032802661.2; *Callorhinchus milii*: XM_042337680.1 (*prrc2b*) and XM_042335521.1 (*prrc2c*). |
| Fish BAT2–+2 fusion audit | Sterlet (A0A444UTE8 / RXM91444.1) and marine medaka (A0A3B3D8N8 / ENSOMET00000004379, 2-exon truncated model with 115 nt Exon 1) reflect automated gene-model frameshift or exon-skipping artifacts rather than ancestral fusions. |
| 4D selection sensitivity checks | All-4D $\Delta$: $+0.261$ (*PRRC2A*), $+0.295$ (*PRRC2B*). Two-sided paired Wilcoxon NSR-4D: $P = 4.77 \times 10^{-7}$ (*PRRC2A*), $P = 2.98 \times 10^{-8}$ (*PRRC2B*). Two-sided Mann–Whitney vs. *PRRC2C*: $P = 7.47 \times 10^{-6}$ (*PRRC2A*), $P = 2.12 \times 10^{-7}$ (*PRRC2B*). |
| 5-frame stop & AA sensitivity | Human hg38 flanking-codon null: 0 vs. 7.59 (*PRRC2A*), 0 vs. 5.76 (*PRRC2B*), 10 vs. 12.61 (*PRRC2C*). Within-gene max $P$ across +1, $-0$, $-1$, $-2$: $1.51 \times 10^{-5}$ (*PRRC2A*), $1.35 \times 10^{-5}$ (*PRRC2B*), $1.00$ (*PRRC2C*). *PRRC2B* GC3: 0.549 inside vs. 0.656 outside. Upstream [prev_b2, b0, b1] +2 AA preservation: 43.0% (*PRRC2A*) and 60.0% (*PRRC2B*) vs. 23.8% (*PRRC2C*; one-sided $P = 4.15 \times 10^{-5}$ and $4.56 \times 10^{-7}$). Two-sided primary AA preservation $P$: $6.28 \times 10^{-5}$ (*PRRC2A*), $6.78 \times 10^{-7}$ (*PRRC2B*). |
| gnomAD v4.1 cohort & sensitivity | 730,947 exomes and 76,215 genomes (1,300 QC-PASS SNVs). Pooled F0=syn non-CpG Fisher: one-sided $P = 1.43 \times 10^{-3}$, two-sided $P = 1.96 \times 10^{-3}$; non-CpG Ti alone (0/12 vs. 65/232, AC $= 0$ vs. 62,444): one-sided $P = 0.0219$, two-sided $P = 0.0396$; asymptotic CMH one-sided $P = 5.44 \times 10^{-5}$; no-$\pm 2$ bp edge sensitivity (0/35 vs. 91/515): OR $= 0.019$, exact two-sided $P = 1.23 \times 10^{-5}$. Per-paralog F0=syn: *PRRC2B* non-CpG Fisher one-sided $P = 0.0268$; *PRRC2C* Fisher one-sided $P = 0.442$, two-sided $P = 0.770$. F0=mis non-CpG Ti: AC $= 1,639$ (+2 SYN), 321 (+2 MIS, $P = 8.17 \times 10^{-3}$), 4 (+2 STOP, $P = 9.85 \times 10^{-4}$); Tv +2 STOP $P = 0.0228$. |
| GTEx v8 flanking-intron ratios | Top alternative internal junction relative to immediate flanking canonical intron: 0.45% vs. Intron 1–2 in *PRRC2A* (chr6:31,622,902--31,624,260; Exon 1 skip chr6:31,620,859--31,623,731); 0.87% vs. Intron 3–4 in *PRRC2B*; $> 99.4$% and $\sim 99$% canonical splicing across exons 1–6. |
